# Patient-identified variant models of Coffin-Siris syndrome in *Caenorhabditis elegans* reveal reproductive and developmental phenotypes

**DOI:** 10.64898/2026.12.12.773577

**Authors:** Erin Marble, Victoria Miranda, Augustin B. Velasco, Emily Munson, Srija Chaudhuri, Eva Messamore, Priya Sivaramakrishnan

**Affiliations:** Center for Computational and Genomic Medicine, Children’s Hospital of Philadelphia, Philadelphia, PA, USA; Department of Pathology and Laboratory Medicine, University of Pennsylvania, Philadelphia, PA, USA; Department of Genetics, University of Pennsylvania, Philadelphia, PA, USA; College of Arts and Sciences, University of Pennsylvania, Philadelphia, PA, USA

**Keywords:** Coffin-Siris syndrome, SWI/SNF, BAF complex, *ARID1B*, *SMARCE1*, *C. elegans*, variant of uncertain significance, functional genomics

## Abstract

Coffin-Siris syndrome (CSS) is a rare developmental disorder linked to variants in genes encoding subunits of the SWI/SNF chromatin-remodeling complexes. Missense variants in *ARID1B* and *SMARCE1* are frequently returned as variants of uncertain significance, complicating molecular diagnosis, with few tractable systems to investigate them *in vivo*. We used CRISPR/Cas9 to introduce four patient-identified missense variants into the orthologous residues of the *Caenorhabditis elegans* SWI/SNF subunits *swsn-3* (*SMARCE1*) and *let-526* (*ARID1B*), alongside a balanced *swsn-3* deletion and an endogenous single-copy *SMARCE1* humanization.

To evaluate phenotypes associated with SWI/SNF dysfunction and CSS, we measured embryonic viability, brood size, larval feeding, adult chemotaxis, and swimming thrashing across our engineered strains. All four phenotyped missense variants in *swsn-3* (*SMARCE1*) and *let-526* (*ARID1B*) significantly increased embryonic lethality, two significantly reduced brood size, and one impaired larval feeding, whereas chemotaxis and thrashing remained largely intact across missense alleles. By comparison, our CRISPR-generated *swsn-3* deletion caused complete adult sterility that was partially rescued by endogenous *SMARCE1* humanization, establishing a graded loss-of-function reference scale for missense variant interpretation.

Alongside characterization of the *in vivo* phenotypes, we utilized 3D structural modeling, stability predictions, human population constraint, and published data to assess the potential mechanism underlying each variant and its cross-species transferability. This computational analysis supported four of the five modeled variants as structurally conserved *C. elegans* models and separated them into two structural classes. The first encompasses buried core-destabilizing substitutions (ARID1B M2088T, SMARCE1 Y126D) and the second comprises non-destabilizing substitutions on the solvent-exposed, DNA-proximal concave face of the HMG box (SMARCE1 Y73C, Y73S). The remaining *let-526 (ARID1B)* variant showed uncertain cross-species transferability due to local pocket divergence.

Together, these findings establish that *C. elegans* models of CSS capture quantifiable reproductive and developmental phenotypes for patient-derived SWI/SNF missense variants, while underscoring the importance of *in silico* 3D structural analysis to evaluate cross-species site equivalence. This pairing of mechanism-aware structural analyses with scalable *in vivo* phenotyping thus additionally provides a framework for prioritizing and interpreting variants of uncertain significance in Coffin-Siris syndrome and other rare SWI/SNF disorders.

## Introduction

Coffin-Siris syndrome (CSS) is a congenital disorder characterized by developmental delay, intellectual disability, coarse facial features, sparse scalp hair and hypoplastic fifth digits or nails (Tsurusaki et al., 2012; Zarate et al., 2016). It is caused by variants in genes encoding subunits of the SWI/SNF (BAF) family of ATP-dependent chromatin-remodeling complexes, including ARID1A, ARID1B, SMARCA4, SMARCB1, SMARCE1, SMARCC2, DPF2, ARID2 and BICRA, as well as in SOX11, a transcription factor regulated by BAF whose variants cause a closely related phenotype (Tsurusaki et al., 2012; Miyake et al., 2014; Bramswig et al., 2017; Barish et al., 2020).

*ARID1B* is the most frequently implicated gene in CSS, accounting for approximately 50-83% of cases (Ge et al., 2026). The great majority of reported pathogenic *ARID1B* alleles are nonsense or frameshift variants consistent with haploinsufficiency (Santen et al., 2012; van der Sluijs et al., 2019). Missense variants are comparatively rare, and a large and growing fraction are classified as of uncertain significance. Recent studies have demonstrated that pathogenic *ARID1B* missense variants can disrupt protein stability, causing destabilization, misfolding, or aggregation (Mermet-Meillon et al., 2024; Bosch et al., 2024). These findings highlight the need for further functional characterization to understand the consequences of *ARID1B* missense variants and their contribution to disease.

This challenge extends across genes associated with CSS. In the ClinVar database, as of December 2026, 40.8% of variants across the eight CSS genes described above and 76.6% of missense variants specifically are classified as variants of uncertain significance (Landrum et al., 2020). With the increasing use of exome and genome sequencing, the number of conflicting and uncertain classifications in clinical repositories has risen far faster than the number of definitive ones (Landrum et al., 2020; Fowler and Rehm, 2024). For individual families, a variant of uncertain significance in a CSS gene leaves diagnosis unresolved.

Functional assays can provide evidence to support variant interpretation, but mammalian systems are slow and expensive at the scale required. Invertebrate model systems including *Caenorhabditis elegans* and *Drosophila melanogaster*, offer rapid cost-effective systems for assessing the functional consequences of human genetic variants. The utility of these models has been demonstrated by the Undiagnosed Diseases Network (UDN), where functional studies in worms and flies have provided evidence supporting disease-associated variants and contributed to rare disease diagnosis and gene discovery (Baldridge et al., 2021).

The SWI/SNF chromatin-remodeling complex is highly conserved in *C. elegans*, with homologs of all major mammalian subunits that have well-characterized, dose-dependent loss-of-function phenotypes (Large and Mathies, 2014; van der Vaart et al., 2020). This conservation, combined with the ease of genetic manipulation and well-characterized developmental phenotypes, makes *C. elegans* a useful model for investigating the functional consequences of CSS-associated variants *in vivo*. This approach has recently been applied to CSS directly. A SOX11 Y116C substitution was engineered at the orthologous residue of SEM-2, the single *C. elegans* SoxC protein, where it behaves as a recessive loss-of-function allele disrupting postembryonic mesodermal development (Baccas and Liu, 2025). While this work demonstrates the utility of *C. elegans* for modeling CSS-associated variants, the functional consequences of patient-associated missense variants in BAF complex subunits themselves remain less well characterized *in vivo*.

Here, we investigate the functional consequences of human missense variants in two SWI/SNF subunits associated with CSS - *ARID1B*, the most frequently implicated gene, and *SMARCE1*, using their *C. elegans* orthologs *let-526* and *swsn-3*, respectively. We combine comparative structural modeling with phenotypic characterization of genome-edited strains to assess the effects of these variants *in vivo*. Given the broad range of developmental, neurological, and gastrointestinal abnormalities associated with CSS and related disorders of transcriptional regulation, we selected assays in *C. elegans* to investigate corresponding aspects of organismal development and function. These included measures of reproductive fitness, embryonic viability, feeding, and locomotion, allowing us to assess the functional consequences of individual missense variants across multiple phenotypic domains. We find that all four phenotyped missense variants increase embryonic lethality, while a subset exhibit reduced brood size or altered feeding. Together, these findings demonstrate the utility of *C. elegans* for investigating the functional consequences of SWI/SNF missense variants and highlight the importance of considering structural conservation when modeling human variants in orthologous systems.

## Results

### Variant selection and orthologous modelling

LET-526 is the worm orthologue of the BAF250/ARID1 family and is the BAF-defining subunit. Homozygous *let-526* deletion mutants (*tm4795* and *gk816*) derived from heterozygous mothers arrest during early larval development, whereas *let-526* RNAi has been reported to cause nearly complete embryonic or larval lethality (Large and Mathies, 2014). This difference may reflect maternally supplied LET-526 in progeny of heterozygous mothers. SWSN-3 is an accessory subunit with a previously characterized partial deletion allele (*tm3647*) that is homozygous viable and fertile. To establish a more complete loss-of-function reference, we used CRISPR/Cas9 to generate a near-complete *swsn-3* deletion, which resulted in sterility with protruding vulva in homozygotes. Together, these null and partial-loss benchmarks establish a graded reference scale against which patient missense variants can be compared.

To investigate the functional consequences of patient-associated missense variants, we selected three SMARCE1 substitutions (Y73C, Y73S, and Y126D) previously reported in individuals with Coffin-Siris syndrome (Table 1; Tsurusaki et al., 2012; Wieczorek et al., 2013; Zarate et al., 2016). We additionally selected ARID1B M2088T, classified as likely pathogenic in ClinVar, and included a second *let-526* variant, S1246F (isoform d; S1273F in isoform c), which models human ARID1B S2072F (canonical isoform S2019F), a substitution previously shown to reduce protein stability in human cells (Mermet-Meillon et al., 2024).

**Table 1.**
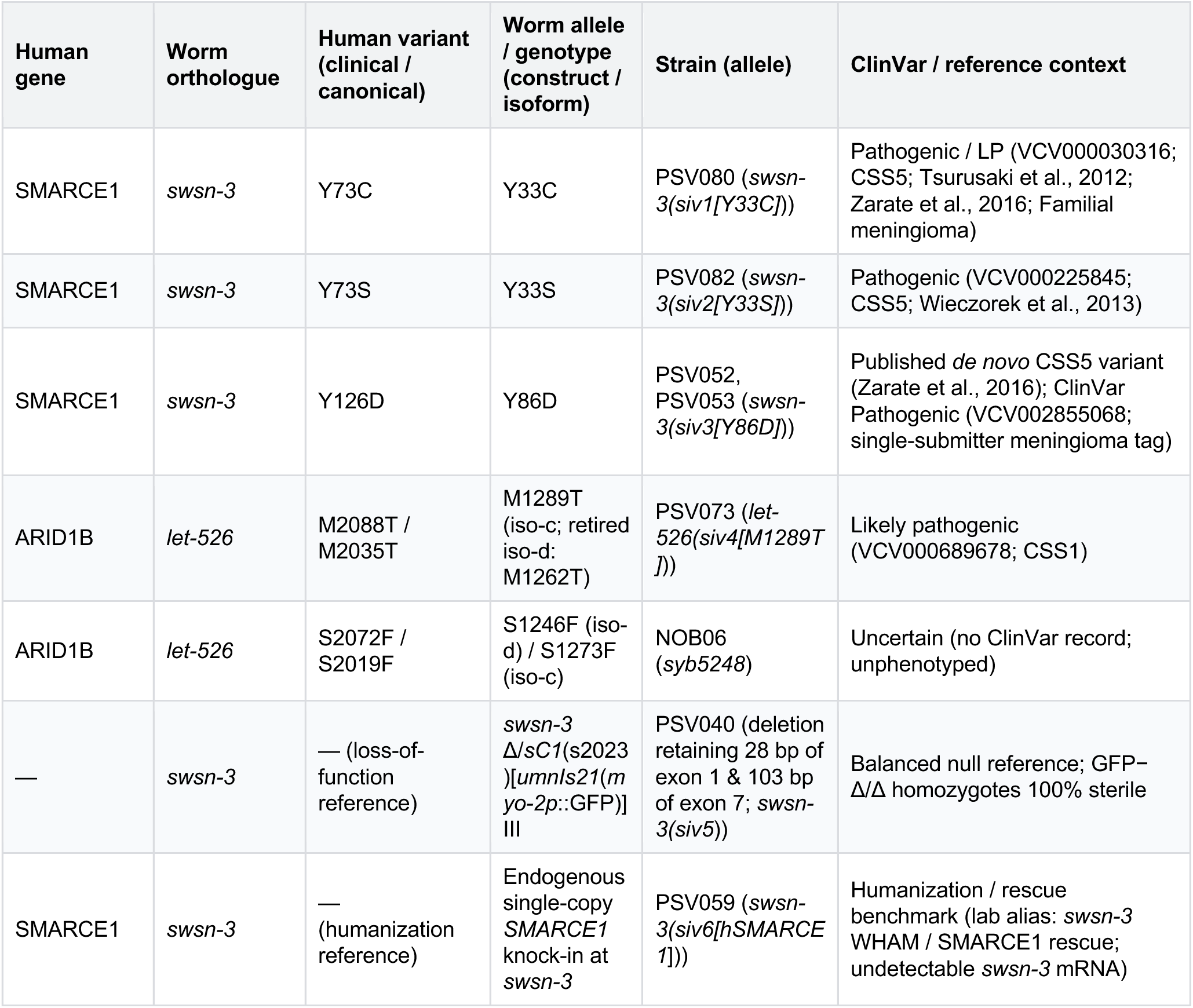
Patient variants and reference strains modeled. Worm strains are named as gene (edited worm residue); the modeled human clinical variant is given in the adjacent column (with canonical UniProt Q8NFD5 numbering after the slash for ARID1B). Note: *let-526*(M1289T) (PSV073; isoform c) corresponds to M1262T in isoform-d numbering, a retired name for the same allele (distinct from the non-orthologous methionine at isoform-c position 1262).

| **Human gene** | **Worm orthologue** | **Human variant (clinical / canonical)** | **Worm allele / genotype (construct / isoform)** | **Strain (allele)** | **ClinVar / reference context** |
|---|---|---|---|---|---|
| SMARCE1 | *swsn-3* | Y73C | Y33C | PSV080 (*swsn-3(siv1[Y33C]*)) | Pathogenic / LP (VCV000030316; CSS5; Tsurusaki et al., 2012; Zarate et al., 2016; Familial meningioma) |
| SMARCE1 | *swsn-3* | Y73S | Y33S | PSV082 (*swsn-3(siv2[Y33S]*)) | Pathogenic (VCV000225845; CSS5; Wieczorek et al., 2013) |
| SMARCE1 | *swsn-3* | Y126D | Y86D | PSV052, PSV053 (*swsn-3(siv3[Y86D]*)) | Published *de novo* CSS5 variant (Zarate et al., 2016); ClinVar Pathogenic (VCV002855068; single-submitter meningioma tag) |
| ARID1B | *let-526* | M2088T / M2035T | M1289T (iso-c; retired iso-d: M1262T) | PSV073 (*let-526(siv4[M1289T]*)) | Likely pathogenic (VCV000689678; CSS1) |
| ARID1B | *let-526* | S2072F / S2019F | S1246F (iso-d) / S1273F (iso-c) | NOB06 (*syb5248*) | Uncertain (no ClinVar record; unphenotyped) |
| — | *swsn-3* | — (loss-of-function reference) | *swsn-3* Δ/*sC1*(s2023)[*umnIs21*(*myo-2p*::GFP)] III | PSV040 (deletion retaining 28 bp of exon 1 & 103 bp of exon 7; *swsn-3(siv5*)) | Balanced null reference; GFP− Δ/Δ homozygotes 100% sterile |
| SMARCE1 | *swsn-3* | — (humanization reference) | Endogenous single-copy *SMARCE1* knock-in at *swsn-3* | PSV059 (*swsn-3(siv6[hSMARCE1*])) | Humanization / rescue benchmark (lab alias: *swsn-3* WHAM / SMARCE1 rescue; undetectable *swsn-3* mRNA) |

Throughout the manuscript, worm strains follow standard *C. elegans* nomenclature (*swsn-3*(Y33C), *swsn-3*(Y33S), *swsn-3*(Y86D), *let-526*(M1289T), and *let-526*(S1246F)), while human variants are referred to by their clinical numbering (e.g., SMARCE1 Y73C, ARID1B M2088T).

### Structure-based characterization of the variant panel

Modeling human missense variants in an orthologous system such as *C. elegans* rests on an often-untested assumption that local sequence conservation reflects conserved three-dimensional architecture and equivalent biophysical consequences upon substitution. Before interpreting our *in vivo* worm phenotypes, we therefore asked for each of the five variants, how is the substitution predicted to disrupt the human protein, and how faithfully does the *C. elegans* orthologue preserve that local structural context?

All five variants we selected are absent from gnomAD v2.1.1/v3, consistent with rare disease-causing alleles. They fall within conserved folded domains - the DNA-binding high-mobility group (HMG) box of SMARCE1 (Y73C, Y73S, and Y126D) and the C-terminal EHD2 domain of ARID1B, an all-helical domain required for the complex to assemble (M2088T and S2072F) (Table 1, Mermet-Meillon et al., 2024). SMARCE1 Y73C, Y73S, and Y126D have all been reported as *de novo* Coffin-Siris syndrome (CSS5) missense variants (Tsurusaki et al., 2012; Wieczorek et al., 2013; Zarate et al., 2016), ARID1B M2088T is classified as likely pathogenic for CSS1 on ClinVar, and ARID1B S2072F currently has no ClinVar entry (Table S1). Standard evolutionary and machine-learning pathogenicity predictors broadly flag all five variants as damaging, although consensus is strongest for the SMARCE1 variants and more mixed for ARID1B (for example, REVEL assigns only moderate scores to both ARID1B alleles, Table S1). However, these general pathogenicity scores do not explain *how* each variant impairs protein function, nor whether that mechanism transfers to *C. elegans*.

To separate variants that destabilize the folded protein core from those that perturb an exposed functional surface, we predicted folding stability changes (ΔΔG) with two complementary 3D structure-based methods, FoldX (Delgado et al., 2019) and ThermoMPNN (Dieckhaus et al., 2024), across full-length AlphaFold models (Jumper et al., 2021; Varadi et al., 2024; Figure 1A, Table S2). At each site we scored all 19 alternative amino acids rather than the patient substitution alone, which shows how tolerant the position is overall. Table S2 reports the saturation floor for each site, the lowest predicted destabilization across all 19 substitutions. A high floor means even the most favorable substitution is destabilizing, so the position tolerates almost no change. The full-length models provided a uniform baseline because the standalone SMARCE1 HMG-box crystal structure (PDB 7CYU; Heo et al., 2020) lacks electron density for five flanking terminal residues that contact Y126. Omitting those flanking residues nearly doubles Y126’s apparent solvent accessibility and lowers predicted Y126D destabilization, although Y126D remains predicted as destabilizing even on the crystal coordinates alone. By contrast, Y73 is unaffected by the missing flanks (Supplementary Figure S1A; Methods).

**Figure 1.**
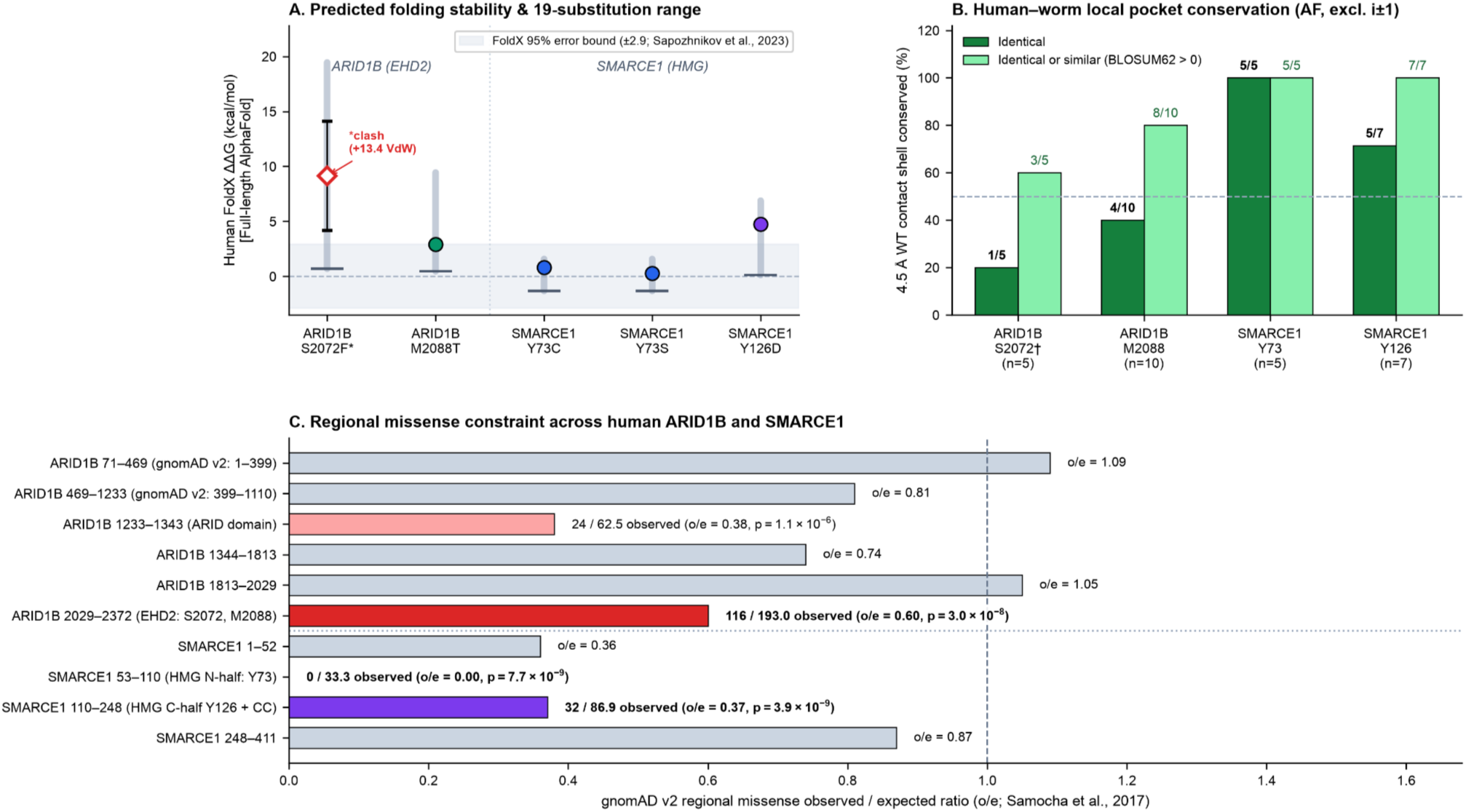
Human structural calibration, local pocket conservation, and regional missense constraint. All panels use one unified human numbering frame: clinical isoform 3 (Q8NFD5-3, 2,372 aa) for ARID1B and canonical isoform 1 (Q969G3, 411 aa) for SMARCE1, with all structural metrics computed dynamically from matched full-length AlphaFold models. (A) Human FoldX ΔΔG (pooled 10-run mean ± SD for SMARCE1; 5-run mean ± SD for ARID1B) with full 19-substitution ranges (gray bars, floor marked) against FoldX’s 95% folding uncertainty upper bound (±2.9 kcal/mol; Sapozhnikov et al., 2023). ∗ARID1B S2072F (open diamond) is a rigid-backbone clash artifact (+13.4 kcal/mol VdW clash) rather than an equilibrium ΔΔG. (B) Human–C. elegans 4.5 Å wild-type side-chain contact-shell conservation on full-length AlphaFold models excluding i±1 sequence neighbors (identical and BLOSUM62 > 0 identical-or-similar fractions). †At ARID1B S2072, two additional residues contacted only by modeled mutant Phe (clinical L2101 to L1302, T2147 to A1367) are excluded from the wild-type shell. (C) gnomAD v2 regional missense constraint (Samocha et al., 2017; Karczewski et al., 2020), with all ARID1B intervals mapped to clinical isoform-3 coordinates (gnomAD v2 boundaries noted in parentheses for the two N-terminal segments) and SMARCE1 minus-strand intervals normalized (HMG box 66–134 spans 53–110 and 110–248), highlighting complete regional missense depletion in gnomAD v2 across SMARCE1 53–110 (0/33.3 observed; descriptive regional-constraint p = 7.7 × 10⁻⁹, with segment breakpoints inferred under the same mutational expectation model rather than a hypothesis-free test of the HMG box). In the ∼10-fold larger gnomAD v4 cohort (∼1.46 million alleles), Y73 itself remains absent and only three ultra-rare singletons appear across the local flanking window (P65Q, P65A, and HMG-box P69L; each AC = 1).

Comparing stability and solvent exposure separated the variants into two distinct biophysical mechanisms (Table S2). ARID1B M2088T and SMARCE1 Y126D occupy buried core positions, score as strongly destabilizing in both FoldX and ThermoMPNN, and are predicted to tolerate very few alternative amino acids. At the similarly buried ARID1B S2072F site, the two predictors disagreed. FoldX’s fixed-backbone model could not pack the bulky phenylalanine without severe atomic overlap, yielding an unreliable energy estimate, whereas ThermoMPNN scored the substitution near neutral. Direct experimental deep mutational scanning (DMS) of human ARID1B EHD2 protein abundance in cells (Mermet-Meillon et al., 2024) provides context for this uncertain computational data. Both M2088T and S2072F severely deplete ARID1B protein levels in human cells, confirming both ARID1B alleles as core-destabilizing (Table S3). By contrast, SMARCE1 Y73C and Y73S lie on the solvent-exposed surface of the HMG box, where predicted folding stability changes fall well within FoldX’s margin of error (Table S2) and most substitutions are predicted to be structurally tolerated, indicating that these alleles do not act simply by unfolding the isolated domain.

Human population constraint and the distribution of known clinical variants independently support this division between variants that destabilize the buried protein core and variants that perturb an exposed functional surface without affecting folding (Figure 1C, Supplementary Figure S1B). Regional missense constraint asks how many protein-changing variants appear in a given stretch of a gene across large reference populations and compares that with how many would be expected by chance. Stretches carrying far fewer variants than expected are likely to be functionally important, because changes there appear not to be tolerated. All four of our variant sites fall within such regions. The depletion is most extreme in the stretch containing Y73, covering SMARCE1 residues 53 to 110, where 33.3 variants would be expected and none at all are observed in gnomAD v2. In the roughly 10-fold larger gnomAD v4 cohort, Y73 itself remains untouched, and only three variants that are reported only once appear anywhere in the surrounding window (P65Q, P65A, and P69L).

The complete absence of variation across this region matters most for Y73, the one site that stability predictions alone would dismiss. Y73 lies on the solvent-exposed surface of the HMG box, and substituting it is predicted to have almost no effect on how the domain folds. Known pathogenic variants also concentrate around it in three dimensions. Four pathogenic ClinVar missense variants fall within 12 Å of Y73, more than expected if such variants were scattered randomly across the folded domain (Table S2). The same enrichment holds around ARID1B M2088, but not around S2072 or Y126D. Y73 therefore appears to occupy a functionally important surface rather than a structurally fragile one.

We next asked whether this two-mechanism pattern holds for patient variants beyond our five. We compared pathogenic and benign ClinVar missense variants, restricting the comparison to residues within the folded domains because burial and predicted stability are not meaningful outside them, and excluding our own study variants so that the pattern was not being tested on the same variants that produced it (Supplementary Figure S1B; Methods). Within those domains, ARID1B pathogenic variants are significantly more buried and more destabilizing than benign ones, supporting core destabilization as the predominant mechanism within those regions. In SMARCE1, too few pathogenic variants fall within the folded domains for the comparison to have statistical power. The SMARCE1 distribution is therefore compatible with both buried and surface mechanisms.

### 3D structural equivalence and cross-species saturation across *ARID1B*/*let-526* and ***SMARCE1*/*swsn-3***

To test whether the 3D environment of each human variant is preserved in the corresponding *C. elegans* proteins, we superimposed the folded domains of the human and worm proteins and located each mutated residue within the available experimental structures (Figure 2, Table S3). Two kinds of structure are used throughout. AlphaFold predicts a protein’s shape from its sequence alone, whereas an experimental structure is one measured directly in the laboratory by X-ray crystallography or cryo-electron microscopy. A crystal structure exists for the human SMARCE1 HMG box (PDB 7CYU). No experimental structure exists for ARID1B, so we used its close human paralogue ARID1A within the BAF base module (PDB 6LTH). Neither worm protein has been determined experimentally. The predicted human SMARCE1 and worm SWSN-3 HMG boxes fold into almost the same shape. Their backbones differ by 0.38 Å after superposition, measured as Cα RMSD, the typical distance between matching backbone atoms. Values well below 1 Å indicate essentially the same fold (Figure 2A, 2B). The human prediction also agrees well with the experimental crystal structure (PDB 7CYU, 0.72 Å RMSD).

**Figure 2.**
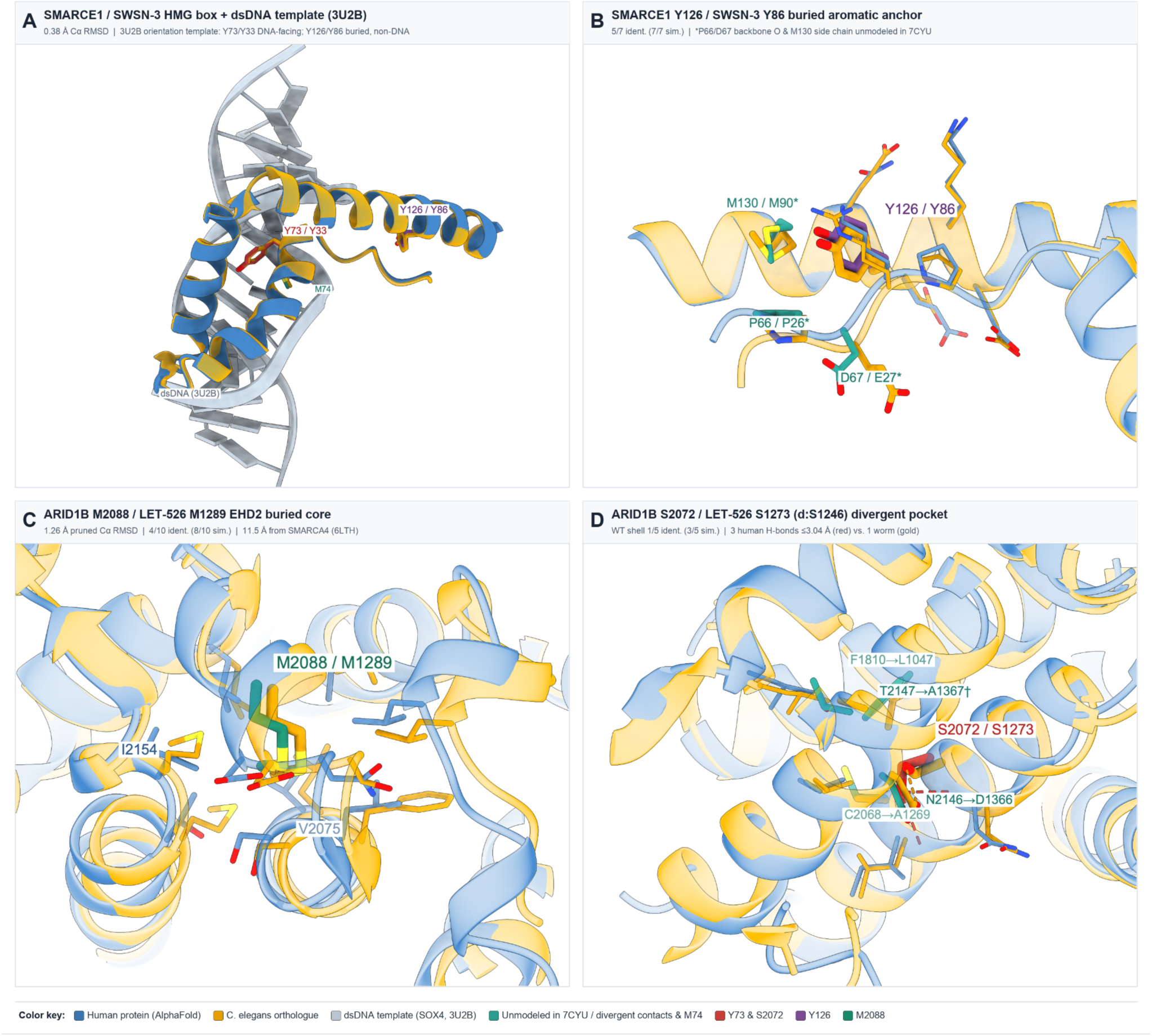
Domain-level 3D structural overlays of human vs. *C. elegans* SWI/SNF variant sites. Human AlphaFold models in blue, superposed *C. elegans* models in gold, mouse SOX4 dsDNA orientation template (PDB 3U2B) in silver-gray, and variant sites highlighted (Y73/Y33 red, Y126/Y86 purple, M2088/M1289 green, S2072/S1273 red). ARID1B labels use clinical isoform 3 numbering (Q8NFD5-3, +53 relative to canonical); LET-526 labels use isoform c numbering (J7SA49, where S1273 = isoform d S1246). (A) SMARCE1 (66–134) vs. SWSN-3 (26– 94) HMG-box superposition (Cα RMSD 0.38 Å, n = 69) aligned to DNA-bound SOX4 as a rigid orientation template only, not a docked complex (Methods), placing Y73/Y33 on the concave DNA-proximal face and Y126/Y86 as a buried, non-DNA-contacting aromatic anchor. (B) Zoomed Y126/Y86 pocket (5 of 7 surrounding residues identical, 7 of 7 similar), asterisks marking flanking contacts unmodeled in crystal PDB 7CYU. (C) Zoomed ARID1B M2088 / LET-526 M1289 EHD2 buried core (1.26 Å pruned Cα RMSD across 329 core pairs, 2.91 Å unpruned across 370; 4 of 10 surrounding residues identical, 8 of 10 similar), ∼11.5 Å from SMARCA4 in PDB 6LTH via ARID1A. (D) Zoomed ARID1B S2072 / LET-526 S1273 (isoform d S1246) pocket (1 of 5 surrounding residues identical, 3 of 5 similar), showing two non-local buried human H-bonds (red dashes) against a single long-range worm H-bond (gold dash). Per-site values and full contact lists are given in Table S3.

Overall backbone agreement is a global measure, however, whereas the environment around a single residue is local. AlphaFold also predicts the worm domains using sequence alignments and structural templates that overlap heavily with those used for the human proteins, so the two models resemble each other partly because they were built from similar information rather than only because the proteins are alike. We therefore examined the local environment of each site directly.

No experimental SMARCE1 structure includes bound DNA, since the crystal structure is DNA-free and BAF complex cryo-EM maps resolve only SMARCE1’s coiled-coil segment (Methods). To determine which face of the HMG box contacts DNA, we therefore aligned both HMG boxes onto a homologous DNA-bound HMG structure (mouse SOX4, PDB 3U2B; Jauch et al., 2012). SOX4 binds ordinary double-stranded DNA at specific sequences, whereas SMARCE1 prefers distorted or four-way junction DNA (Heo et al., 2020). We also held both structures rigid when overlaying them and did not relax the atoms afterwards, so some side chains sit implausibly close to the template DNA. We therefore used the overlay only to establish which face of the HMG box points toward DNA, and not as a model of SMARCE1 bound to DNA (Methods). The overlay separated the two SMARCE1 sites cleanly. Y73 lies on the concave, solvent-exposed face that points toward DNA, and all five residues surrounding it are identical in the worm protein (Figure 1B, Figure 2A). Y126 instead sits buried and away from the DNA face, where its aromatic ring packs against the ends of the HMG domain, the same contacts missing from the crystal structure. Five of the seven residues surrounding Y126 are identical in worm and the remaining two are chemically similar (Figure 1B, Figure 2B).

The folded C-terminal EHD2 domains of human ARID1B and worm LET-526 also share the same core architecture, though less closely than the SMARCE1 and SWSN-3 HMG boxes. Across the ordered residues the two models differ by 1.26 Å, rising to 2.91 Å when no outlying regions are excluded (Figure 2C, 2D, Table S3; Methods). ARID1B itself has never been solved experimentally, so we located M2088 and S2072 in its close paralogue ARID1A, which is 82.6% identical to ARID1B across this domain, within a 3.0 Å cryo-electron microscopy structure of the human BAF base module (PDB 6LTH; He et al., 2020). Both residues sit buried inside the EHD2 core, and neither touches SMARCA4, the subunit that carries out the complex’s remodeling activity. Their effects are therefore unlikely to arise from disrupting contact with the catalytic machinery, pointing instead to destabilization of the domain itself.

Mapping both sites onto the closely related paralogue ARID1A (82.6% EHD2 sequence identity) in the 3.0 Å human BAF cryo-EM structure (PDB 6LTH; He et al., 2020) places both residues buried inside the EHD2 core within the BAF base module (Mermet-Meillon et al., 2024), with neither directly contacting the catalytic subunit SMARCA4 (Table S2, Table S3).

A shared 3D fold does not guarantee that mutations behave identically across species, so we simulated all 19 possible amino-acid substitutions at each site in matched human and worm models (Figure 3A–D, Table S3). Cross-species stability profiles agree closely at three of the four sites. At SMARCE1 Y73 / SWSN-3 Y33, human and worm profiles are nearly superimposable (Figure 3C), with both species tolerating most substitutions without unfolding the domain. At SMARCE1 Y126 / SWSN-3 Y86, both orthologues require an aromatic side chain and destabilize sharply upon Y-to-D substitution (Figure 3D). At ARID1B M2088 / LET-526 M1289, mutational destabilization likewise tracks closely across species (Figure 3A). Published human ARID1B EHD2 DMS data mirror this site-wide intolerance, with most substitutions at M2088 collapsing protein abundance and only a few hydrophobic alternatives (L, I, and F) well tolerated (Mermet-Meillon et al., 2024; Table S3).

**Figure 3.**
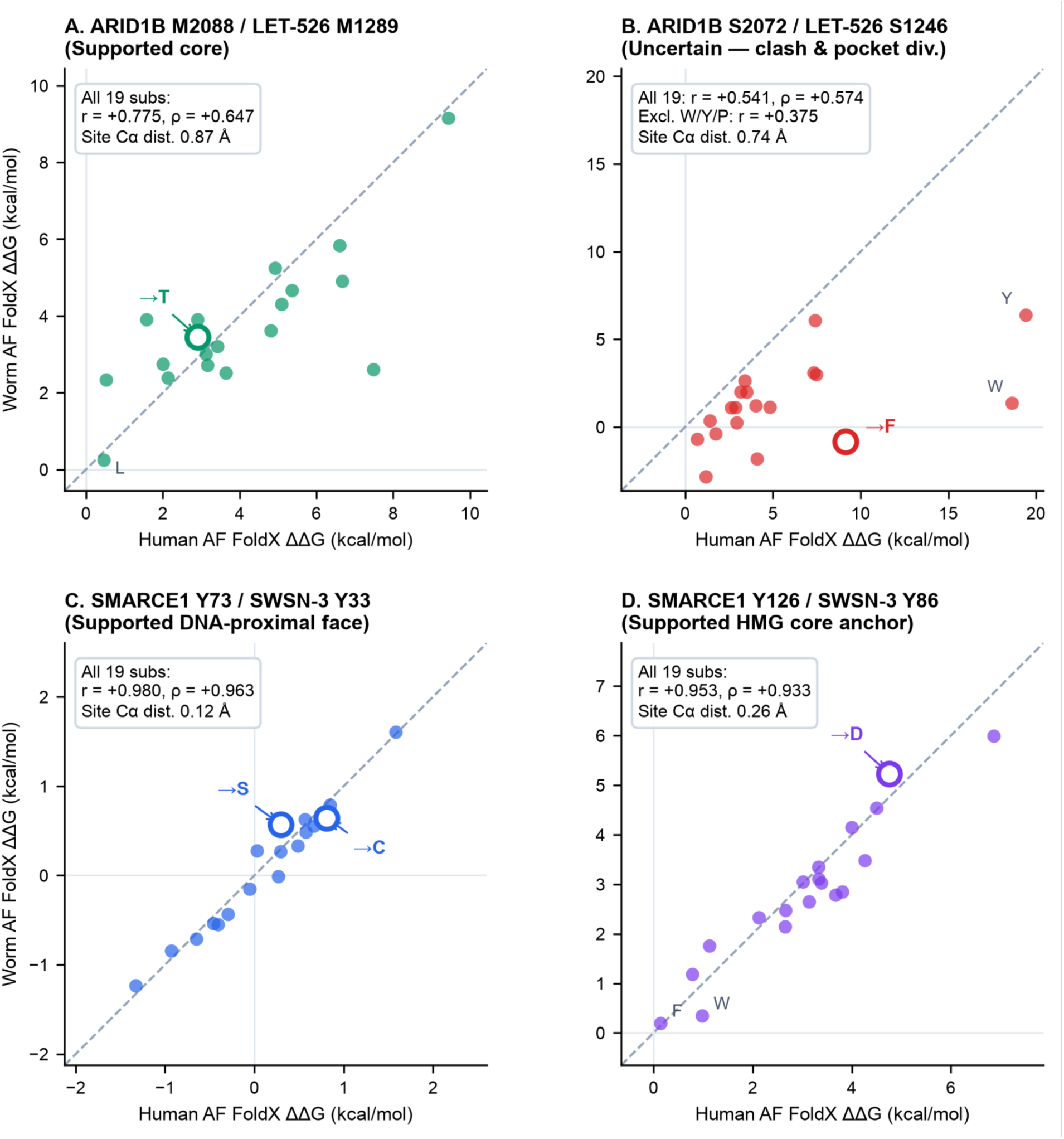
Cross-species 19-substitution FoldX saturation equivalence across all four modeled sites. Matched full-length AlphaFold FoldX ΔΔG across all 19 substitutions (5-run saturation-scan batch plotted throughout for internal all-19 consistency; worm vs. human; open circles = clinical variants; dashed line = identity; insets show single-site Cα distances after domain superposition; pooled 10-run clinical values are reported in Tables S2–S3) for (A) ARID1B M2088 / LET-526 M1289 (L annotated at the hydrophobic floor), (B) ARID1B S2072 / LET-526 S1246 (iso-c S1273; W/Y labeled; excluding the three FoldX modelling outliers W, Y, and P lowers r from +0.541 to +0.375), (C) SMARCE1 Y73 / SWSN-3 Y33, and (D) SMARCE1 Y126 / SWSN-3 Y86 (aromatic floor F/W annotated).

By contrast, cross-species transferability at ARID1B S2072 / LET-526 S1246 (isoform c: S1273) is uncertain (Table S3). Cross-species FoldX agreement is much weaker, particularly once three modelling outliers (W, Y, and P) are excluded (Figure 3B), and the clinical S-to-F substitution behaves inconsistently across species, where it clashes in the tight human cavity while scattering widely across runs in worms. Direct 3D inspection explains this mismatch (Figure 2D). Human S2072 sits inside a tight cavity anchored by two non-local buried hydrogen bonds (plus a local backbone contact), whereas only 1 of 5 surrounding structural neighbors is identical in worm LET-526 (Figure 1B). Those pocket-wall substitutions replace bulkier or hydrogen-bonding neighbors with smaller or altered side chains, leaving only a single long-range hydrogen bond in worms. Although published human DMS data show that nearly every substitution at S2072 collapses ARID1B abundance, both human and worm ThermoMPNN miss this site-wide vulnerability (Mermet-Meillon et al., 2024; Table S3). Thus, while S2072F clearly destabilizes human ARID1B in cells, local pocket divergence leaves its impact in *C. elegans* uncertain prior to phenotyping.

Whether agreement at our four sites is meaningful depends on how much agreement is typical at any conserved site. We therefore used ThermoMPNN to compare human and worm 19-substitution profiles across every conserved ordered site in both protein pairs (Supplementary Figure S1C). Agreement was almost universally high, exceeding r = 0.9 at most sites, and S2072 fell in the middle of that distribution rather than at the bottom. ThermoMPNN agreement therefore does not separate sites that transfer from sites that do not, consistent with the two models having been built from overlapping information. The divergence at S2072 was apparent only from the direct comparison of surrounding residues described above (Figure 2D).

Overall, our stability predictions, human population constraint data and direct 3D structural comparisons lead to two conclusions. First, the five variants fall into two biophysical groups. SMARCE1 Y73C and Y73S lie on an exposed surface of the HMG box that faces DNA, and substituting them is predicted to leave the fold intact, so they are unlikely to act by unfolding the domain. ARID1B M2088T, ARID1B S2072F and SMARCE1 Y126D instead sit in buried cores, where they destabilize the fold directly. Published measurements of ARID1B protein levels in human cells confirm this for both ARID1B variants. Second, four of the five variants sit at positions that are structurally equivalent in C. elegans and can therefore be modeled there. LET-526 M1289T and the three SWSN-3 substitutions Y33C, Y33S and Y86D all occupy positions whose surrounding residues match their human counterparts. ARID1B S2072F / LET-526 S1246F is the exception, because the residues surrounding this site differ substantially between the two species, so the same substitution may not have the same consequence in the worm.

### SWI/SNF missense variants exhibit allele-dependent effects on brood size

We estimated total progeny produced by individual animals using a standard brood size assay (Kwah and Jaramillo-Lambert, 2023; Figure 4A, Table S4). Brood size differed significantly across the nine-genotype panel (Kruskal–Wallis test, p = 9.4 × 10⁻⁶). Homozygous *swsn-3* deletion animals were completely sterile, producing no progeny, and the balanced *swsn-3* Δ/*sC1* heterozygotes also exhibited significantly reduced brood size compared to wild type. The endogenous humanized *SMARCE1* strain showed a severely reduced brood size. Fertility was restored relative to the sterile deletion homozygotes, but remained far below wild type, indicating that the human protein supports only limited SWSN-3 function.

**Figure 4.**
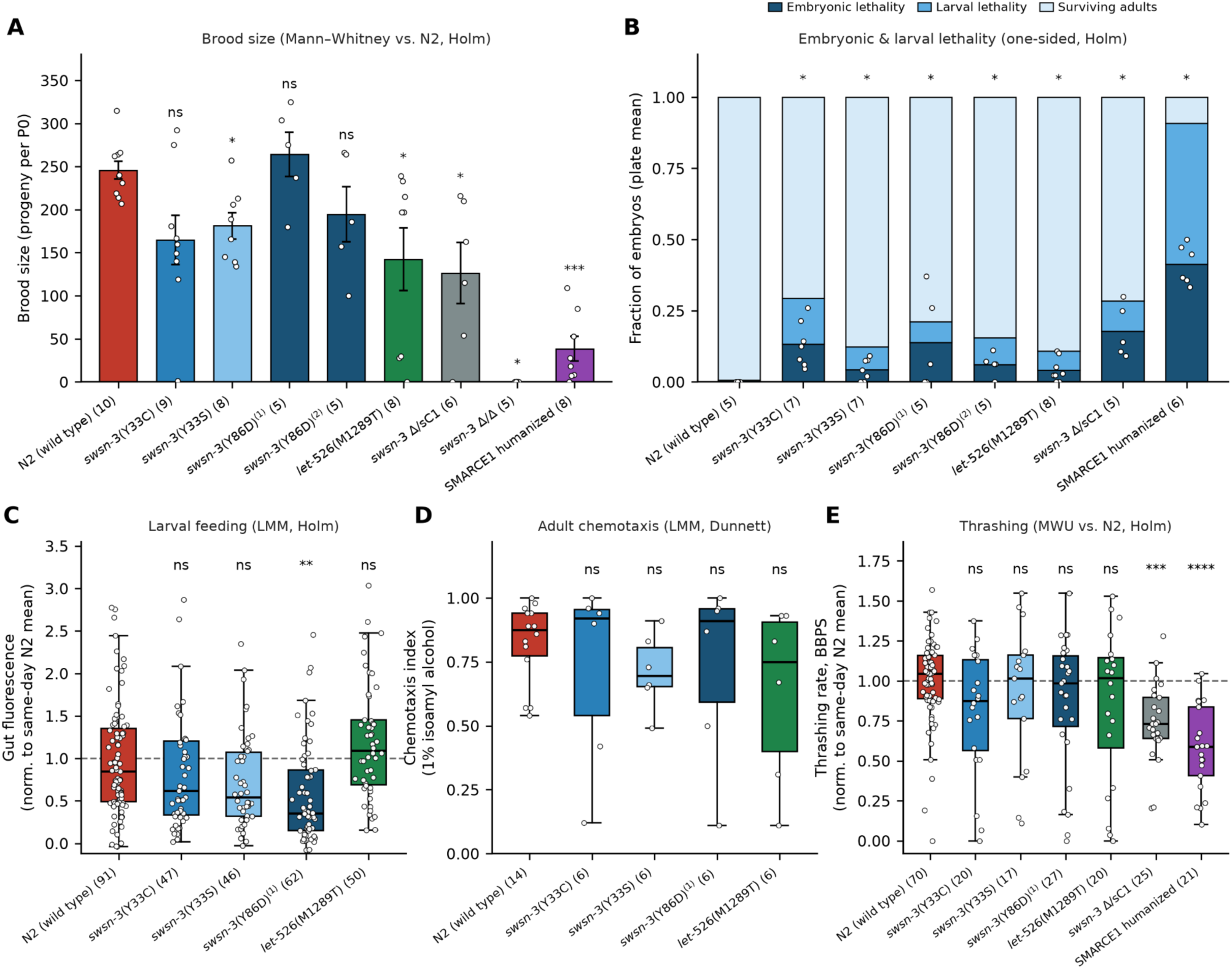
Quantitative *C. elegans* phenotypes across the CSS missense variant panel and reference controls. (A) Brood size of individual P0 animals (mean ± SEM with individual animals overlaid; P0 counts shown beneath each genotype; two-sided Mann–Whitney U vs. N2, Holm-adjusted across eight comparisons). (B) Embryonic and larval lethality shown as stacked plate-mean fractions of embryonic lethality, larval lethality, and surviving adults; white points show individual-plate embryonic lethality fractions and plate counts are given beneath each genotype (one-sided Mann–Whitney U vs. N2, Holm-adjusted across all seven comparisons; *sC1*/*sC1* balancer homozygotes are viable Dpy). (C) Larval bead feeding: L1 gut fluorescence (corrected integrated density) after a 2-h bead feed, normalized to same-day N2 mean (dashed line; LMM with assay day as random effect, Holm-adjusted). (D) Adult chemotaxis index toward 1% isoamyl alcohol across seven assay days (N2, n = 14; each patient variant, n = 6; LMM with day as random effect, Dunnett-style contrasts vs. N2). (E) Automated swimming thrashing (body bends per second, BBPS, normalized to same-day N2 mean; dashed line) across 10 assay days (n = 200 worms; each mutant strain recorded on 3 days alongside N2; two-sided Mann–Whitney U test vs. same-day N2, Holm-adjusted across six comparisons, including *let-526*(M1289T); validated against blinded manual scoring in Supplementary Figure S2). Boxes show median and IQR with individual observations overlaid. * p < 0.05, ** p < 0.01, *** p < 0.001, **** p < 0.0001; ns, not significant.

Among the missense variants, *swsn-3*(Y33C) and *swsn-3*(Y33S) both reduced mean brood size, by 33% and 26% relative to wild type, although only Y33S remained significant after correction for multiple comparisons (Table S4). The Y33C distribution was strongly bimodal where one of nine animals produced a single progeny while the remainder fell within the wild-type range, consistent with incomplete penetrance rather than a uniform reduction. *let-526*(M1289T) showed the largest reduction among the missense alleles, 42% below wild type, and likewise reflected a subset of severely affected animals, with three of eight producing 30 or fewer progeny. Neither independently generated *swsn-3(Y86D)* line differed significantly from wild type, although both were assayed at the smallest sample size in the panel.

### Embryonic lethality is a consistent phenotype across SWI/SNF missense variants

To determine whether the variants also affected progeny survival, we transferred a known number of embryos to fresh plates and monitored their development through adulthood, quantifying embryonic and larval lethality (Figure 4B). All wild type embryos hatched and essentially all survived till adulthood. The *swsn-3* Δ/*sC1* balanced strain exhibited 17.8% embryonic and 10.7% larval lethality, so roughly a quarter of its progeny failed to reach adulthood (Table S5). Because sC1/sC1 balancer homozygotes are viable Dpy animals rather than embryonic lethal, this reflects loss of *swsn-3* in the Δ/Δ segregants rather than lethality of the balancer. The endogenous SMARCE1 humanized strain was far more severely affected, with 41.3% embryonic and 49.6% larval lethality and fewer than one in ten progeny surviving to adulthood. Thus, although human SMARCE1 partially restored fertility in the swsn-3 deletion background, developmental viability remained severely compromised.

In contrast, the missense variants showed smaller but consistent increases in embryonic lethality relative to wild type. *swsn-3(Y33C)* was the most affected at 13.3%, with the two independently generated *swsn-3(Y86D)* lines at 13.9% and 6.2%, and *swsn-3*(Y33S) and *let-526*(M1289T) showing the smallest increases at 4.3% and 4.2%. All four missense variants remained significant after correction for multiple comparisons (Table S5).

Embryonic lethality is thus the most consistently penetrant phenotype in the panel, detected in every variant assayed and in both independent lines of the one allele measured twice.

### Reduced intestinal bead accumulation in *swsn-3* Y86D animals

Gastrointestinal difficulties, including feeding problems and constipation, are common in individuals with CSS. Thus, we investigated whether SWI/SNF missense variants affect feeding in *C. elegans*. Synchronized L1 animals were exposed to fluorescently labeled microspheres (see Methods) for two hours, followed by quantification of gut fluorescence as a measure of bead accumulation (Figure 4C, Table S7). Because genotypes were not all collected on every imaging day, each animal was normalized to the mean of wild-type animals collected on the same day for display, and genotype effects were assessed on raw corrected integrated density with a linear mixed model treating collection day as a random effect.

*swsn-3*(Y86D) animals ingested significantly fewer beads than wild type (median 0.355 of same-day wild type). *swsn-3*(Y33S) showed a reduction in the same direction, to about half of wild type, but did not reach significance in the primary analysis. Neither *swsn-3*(Y33C) nor *let-526*(M1289T) differed from wild type (Table S7).

### Chemotaxis toward isoamyl alcohol is largely preserved across missense variants

To assess potential sensory and neuronal deficits, we measured chemotaxis to a volatile attractant (1% isoamyl alcohol) in the four missense variants (Figure 4D, Table S8). Wild-type animals showed a mean chemotaxis index of 0.824 ± 0.158. None of the variants differed significantly from wild type in positively responding to the attractant. *let-526*(M1289T) showed the largest reduction in mean chemotaxis index, with the three *swsn-3* variants clustered closer to wild type. Variability across *let-526*(M1289T) plates was also the highest in the panel, with some approaching wild-type performance and others substantially below it. Given the plate-to-plate variability of this assay, these data exclude large chemotaxis deficits but would not resolve a reduction of the magnitude observed in *let-526*(M1289T). Thus, attraction to isoamyl alcohol appears largely preserved in the variants examined.

### Thrashing is reduced in *swsn-3* reference strains but preserved across missense variants

To evaluate swimming locomotion across the panel, we measured midbody thrashing rate (body bends per second, BBPS where one bend equals one change in midbody bending direction, so one full left–right cycle comprises two bends) across 200 individual worms (each mutant strain assayed alongside wild-type; Figure 4E, Table S6). Automated counts were validated against blinded manual scoring across 24 randomly selected recordings (Pearson r = 0.97; Supplementary Figure S2).

The endogenous SMARCE1 humanization strain and the *swsn-3* Δ/*sC1* balanced worms thrashed at 58% and 74% of the rate of N2 recorded on the same days. The humanized strain remained significant in a secondary analysis accounting for recording day, whereas the Δ/sC1 result was borderline. By contrast, none of the four missense variants differed significantly from N2 in either analysis. Their mean normalized rates ranged from 80% to 92% of wild type, and their distributions overlapped wild type closely (Figure 4E, Table S6).

### SWI/SNF disruption is associated with altered vulval and gonad morphology

Given the reproductive defects observed in the brood size assays, we examined vulval and gonadal morphology in adult animals (Figure 5). Previous studies have demonstrated that SWI/SNF subunits regulate somatic gonad development in *C. elegans*. In particular, LET-526 is required for the production of distal tip cells (DTCs), which guide gonadal arm development, while disruption of other SWI/SNF subunits has also been associated with abnormal gonadal morphology (Shibata et al., 2012; Large and Mathies, 2014).

**Figure 5.**
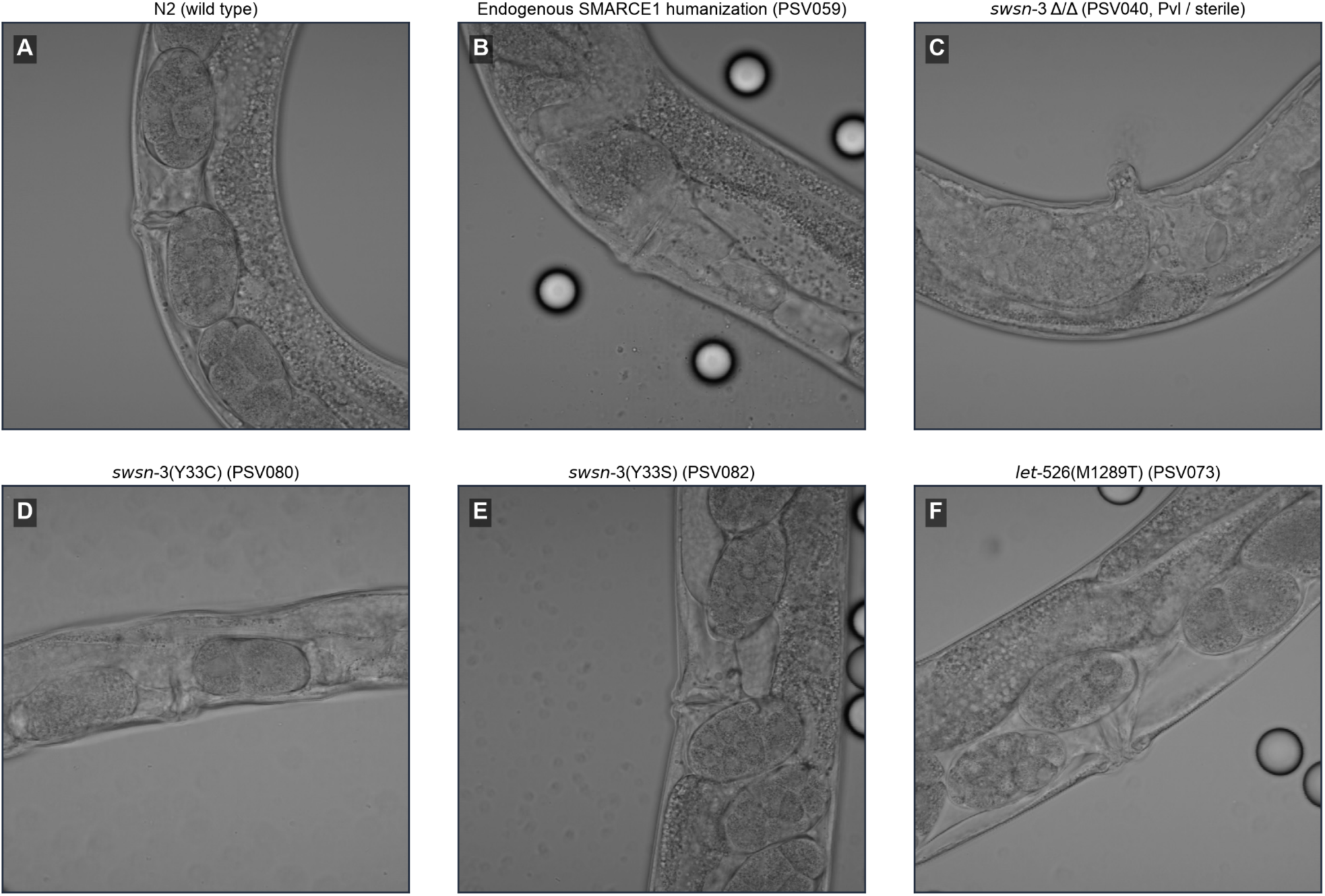
Vulval and gonad morphology. Representative confocal brightfield images (0.91× crop) of synchronized adults centered on the vulva. (A) N2 (wild type), normal vulval opening and symmetrical embryos. (B) Endogenous SMARCE1 humanization (PSV059), disorganized gonad and lack of a defined vulval sphincter. (C) Picked GFP− *swsn-3* Δ/Δ homozygote (PSV040), protruding vulva (Pvl) with no embryos, consistent with complete sterility. (D) *swsn-3*(Y33C) (PSV080), normal vulval morphology. (E) *swsn-3*(Y33S) (PSV082) and (F) *let-526*(M1289T) (PSV073), non-wild-type vulval morphology. Images acquired at identical magnification.

Wild-type animals showed normal vulval morphology with embryos in the proximal gonad (Figure 5A). In contrast, homozygous *swsn-3* deletion worms exhibited a protruding vulva (Pvl) and produced no embryos, consistent with their complete sterility (Figure 5C), while the endogenous *SMARCE1* humanized strain lacked a defined vulval sphincter and showed disorganized proximal gonad tissue (Figure 5B). Among the variants, we observed abnormalities in vulval morphology. *swsn-3(Y33S)* (Figure 5E) and *let-526*(M1289T) (Figure 5F) showed non-wild-type vulval morphology, whereas *swsn-3*(Y33C) retained a normal vulval opening (Figure 5D). These observations are consistent with established roles of SWI/SNF in reproductive tissue development and suggest that vulval abnormalities may contribute to the reduced brood sizes observed in some variants.

## Discussion

Understanding the functional consequences of missense variants in SWI/SNF chromatin-remodeling complexes remains an important challenge in interpreting Coffin-Siris syndrome (CSS)-associated genetic variation. Here, we used *C. elegans* to characterize patient-associated variants in two conserved SWI/SNF subunits, LET-526/ARID1B and SWSN-3/SMARCE1. Across the four missense variants examined, we identified consistent defects in embryonic viability, alongside variant-dependent effects on brood size and feeding. These findings extend previous studies of SWI/SNF function in *C. elegans* and recent efforts to model CSS-associated variants in worms (Large and Mathies, 2014; Baccas and Liu, 2025), demonstrating that individual missense substitutions can produce measurable, yet distinct, consequences during organismal development.

Embryonic lethality was the most consistent phenotype across the missense variants, whereas reproductive and behavioral phenotypes differed between alleles. These differences suggest that developmental processes may vary in their sensitivity to perturbations of SWI/SNF function. Previous studies have established critical roles for SWI/SNF complexes in cell fate specification and somatic gonad development in *C. elegans* (Shibata et al., 2012; Large and Mathies, 2014). In particular, LET-526 is required for distal tip cell development, which is essential for normal gonadal morphogenesis. Our observations of altered vulval and gonadal morphology are consistent with these established developmental functions and raise the possibility that defects in reproductive tissue development contribute to the reduced fertility observed in some missense strains. In contrast, chemotaxis and swimming locomotion were largely preserved across the missense variants, suggesting that reproductive and developmental assays may be particularly informative for detecting functional consequences of these substitutions. More broadly, the differences between variants raise the question of whether individual SWI/SNF substitutions produce different degrees of functional impairment or preferentially affect particular developmental processes.

Our loss-of-function and humanization strains provide additional context for interpreting the missense phenotypes. The near-complete *swsn-3* deletion resulted in sterility, whereas endogenous replacement with human SMARCE1 partially restored reproductive function but did not restore normal developmental viability. These findings demonstrate that human SMARCE1 retains some functional compatibility with the worm SWI/SNF complex, while suggesting that conservation of protein sequence does not necessarily ensure complete functional interchangeability. Together, the deletion, humanization, and missense strains provide a useful framework for examining how different perturbations of a conserved chromatin-remodeling subunit affect organismal development.

An important finding of this study is that variants affecting conserved SWI/SNF subunits may act through distinct molecular mechanisms. Our structural analyses suggest that ARID1B M2088T and SMARCE1 Y126D destabilize buried structural regions, whereas SMARCE1 Y73C and Y73S occur on a conserved, DNA-facing surface of the HMG box without substantial predicted effects on protein folding. Notably, substitutions at this exposed residue nevertheless produced developmental phenotypes in *C. elegans*, suggesting that protein destabilization is not the only potential mechanism through which SWI/SNF missense variants impair function. These findings raise questions about whether individual substitutions alter protein abundance, DNA interactions, recruitment of SWI/SNF complexes, or downstream transcriptional regulation. The two substitutions at SWSN-3 Y33 are particularly interesting in this regard, as different amino acid changes at the same position may produce distinct functional consequences.

Human clinical genetics supports this interpretation for SMARCE1 Y126D. Heterozygous loss-of-function *SMARCE1* alleles cause an inherited predisposition to multiple meningiomas without CSS (Smith et al., 2013), whereas the HMG-box missense alleles modeled here have been reported in individuals with CSS (Tsurusaki et al., 2012; Wieczorek et al., 2013; Zarate et al., 2016). Y126D therefore does not behave as a complete loss of protein. Its predicted destabilization most likely disrupts the DNA-binding HMG domain while leaving the coiled-coil region able to incorporate into BAF complexes. Our worm data are consistent with this interpretation, since *swsn-3*(Y86D) causes developmental and feeding deficits without the sterility of the *swsn-3* deletion.

These observations also have practical implications for selecting human variants for functional studies in model organisms. Variant prioritization typically considers clinical evidence, population frequency, sequence conservation, and computational pathogenicity predictions. Our findings suggest that conservation of the local three-dimensional structural environment is another important consideration, particularly for missense substitutions within folded domains. This is illustrated by ARID1B S2072F, whose corresponding worm substitution, LET-526 S1246F, occurs at a conserved residue but within a substantially different local structural environment. Although experimental studies have demonstrated that S2072F destabilizes human ARID1B (Mermet-Meillon et al., 2024), the same effect cannot be assumed in the worm. Examining the surrounding residues, predicted molecular mechanism, and available human functional evidence may therefore help prioritize variants for which an orthologous model is most informative. Conversely, variants with divergent structural environments provide opportunities to investigate which aspects of protein function are conserved and which have evolved between species.

A major question emerging from this work is how these different classes of variants affect transcriptional regulation. As SWI/SNF complexes regulate chromatin accessibility and gene expression, transcriptional profiling provides an opportunity to connect the predicted molecular consequences of missense substitutions with their organismal phenotypes. Comparing gene-expression changes in *let-526* missense variants with those caused by *let-526* RNAi could help determine whether individual substitutions produce transcriptional changes resembling reduced LET-526 function or alter distinct regulatory programs. Such analyses may also reveal whether shared developmental phenotypes arise from common transcriptional changes or whether different molecular perturbations converge on similar organismal outcomes. More broadly, identifying affected pathways could guide subsequent investigations into tissue-specific developmental defects and help explain the variable phenotypes associated with SWI/SNF dysfunction.

Although the homozygous worm models do not fully reproduce the heterozygous genetic context of CSS, they provide a tractable system for assessing the functional consequences of individual missense substitutions and investigating their downstream effects. Together, our findings demonstrate the value of combining structure-informed variant selection with quantitative *in vivo* phenotyping to study SWI/SNF-associated disorders. Extending this approach to transcriptional profiling and additional alleles will help elucidate how distinct perturbations of conserved chromatin-remodeling proteins translate into developmental phenotypes, providing a foundation for the functional interpretation of missense variants in CSS and related disorders.

## Methods

### Strains and maintenance

Animals were maintained at 20°C on NGM plates seeded with *E. coli* OP50 by standard methods (Brenner, 1974). Strains used in this study are listed in Table 1 and in the Results. The *swsn-3* deletion strain PSV040 (CRISPR/Cas9 near-complete coding deletion retaining only 28 bp of exon 1 and 103 bp of exon 7, is maintained over the *sC1*(s2023)[umnIs21 (myo-2p::GFP)] III balancer; homozygous deletion animals were identified by absence of the pharyngeal GFP marker. The endogenous single-copy *SMARCE1* humanization reference strain PSV059 replaces native *swsn-3* coding sequence with human *SMARCE1* and is maintained without a balancer.

### Variant construction

Human and *C. elegans* protein sequences were aligned to confirm conservation of the target residue. Guide RNAs were designed against the orthologous worm codon and injected with Cas9 protein together with a single-stranded repair template carrying the intended residue change, two silent mutations to prevent re-cutting and to permit genotyping, and homology arms. Edited progeny were enriched using a dumpy co-CRISPR phenotypic selection marker (Arribere et al., 2014), and candidate lines were verified by Sanger sequencing to confirm incorporation of the intended missense and silent edits and to distinguish homozygous from heterozygous animals. Edited strains were outcrossed to N2 before phenotyping.

### Brood size and embryonic viability

Individual L4 animals were picked to separate plates and transferred daily for three days. Unhatched embryos and live larvae were counted on each plate on each day. Brood size is the sum of live larvae and unhatched embryos across all three days. Embryonic viability is live larvae as a percentage of that total. Primary brood analyses (Table S4, Figure 4A) use the curated plate set retaining zero-brood sterile animals uniformly across all genotypes.

### Embryonic and larval lethality

Embryos were transferred to fresh plates and scored for hatching; hatched animals were followed to adulthood. Embryonic lethality is the fraction of transferred embryos that failed to hatch; larval lethality is the fraction that hatched but failed to reach adulthood. Because *sC1*/*sC1* balancer homozygotes are viable Dpy (*dpy-1*), balanced PSV040 (*swsn-3* Δ/*sC1*) was included in embryonic lethality testing against N2 alongside all other strains.

### Fluorescent bead feeding assay

L1 animals were synchronized by overnight hatching in M9 and fed 587 nm-labeled Polybead fluorescent microspheres for two hours. Animals were mounted and imaged as confocal z-stacks in the mCherry and brightfield channels. Z-stacks of the mCherry channel were sum-projected in Fiji/ImageJ (Schindelin et al., 2012), and gut fluorescence was quantified as corrected integrated density (CorrIntDen = integrated density − area × mean background). Wild-type animals were collected on every imaging day; other genotypes were not. Each animal was therefore normalized to the mean CorrIntDen of wild-type animals collected on the same day for display (Figure 4C, Table S7).

### Chemotaxis

Chemotaxis assays were performed on unseeded NGM plates divided into four quadrants, with two technical trials per genotype per assay day. Synchronized young adult animals were suspended in M9 buffer (∼70 worms in 15 µL) and placed at the center of the plate. Two microliters of 1% isoamyl alcohol diluted in water were spotted at the outer edge of two opposite quadrants, and 1 µL of 0.1 M sodium azide was applied to all four quadrant spots to immobilize arriving animals. After 1 h, animals in each quadrant were counted and the chemotaxis index was calculated as CI = (worms in isoamyl alcohol quadrants − worms in control quadrants) / total worms

### Thrashing

Individual worms were transferred to 10 µL of M9 buffer. Brightfield image sequences of 10 s were acquired at 40x with a Hamamatsu Orca Flash 4 camera controlled by HCImage (25–33 frames per second). The frame rate of each recording was calculated from the per-frame capture times written by the camera software, and recordings missing more than 10% of the expected frames were excluded.

Automated quantification. Body bends were quantified with a custom Python script (thrash_counter.py v2.6; Python 3.13 with NumPy, SciPy and OpenCV). Frames were converted to grayscale and downscaled to 512 px on the longest side. Uneven illumination was corrected by subtracting each frame from its grayscale morphological closing (41 × 41 px), and the worm was segmented with an Otsu threshold (Otsu, 1979) computed from 12 evenly spaced frames. The centerline was obtained by skeletonization (Zhang–Suen thinning; Zhang and Suen, 1984) and resampled to 49 equally spaced points. Head–tail orientation was kept consistent by matching each centerline to the previous frame; within each continuous stretch of tracking, the head was assigned as the end from which bending waves propagate. The midbody bend angle was defined as the change in body tangent angle between 30% and 70% of body length; single-frame excursions of more than 80° from both neighboring frames were removed as tracking artifacts, and gaps of up to 0.4 s were linearly interpolated. Frames in which the worm was detected at normal size but no centerline could be traced were classified as coiled; coiled time was counted as time without thrashing. A body bend was scored at each extreme of the midbody bend angle that was followed by a reversal of at least 40°, so one full left–right cycle comprises two bends. The edge of the drop was detected automatically, and bends were counted only while the worm was away from it, excluding 0.5 s before and after each contact and edge-free stretches shorter than 1.5 s. Thrashing rate is reported as body bends per second (BBPS) over this edge-free time. Recordings were excluded if the worm spent less than 5 s away from the drop edge, if part of the worm remained stationary for more than 90% of the recording, or if the worm could not be tracked in more than 10% of frames for reasons other than coiling. Slow or non-thrashing worms were retained. Each worm’s BBPS was normalized to the mean of N2 worms recorded on the same day. Of 276 recordings made on 10 days, 200 were included (N2 70, PSV040 25, PSV052 27, PSV059 21, PSV073 20, PSV080 20, PSV082 17; each mutant strain on 3 days). 76 were excluded: 73 automatically (59 with less than 5 s away from the drop edge, 13 with a worm stuck in place, 1 with dropped frames) and 3 by hand (one folder containing frames of several recordings, one file with an uncertain strain label, and one worm whose tail was stuck to the surface). One folder held a complete recording together with 75 frames of an interrupted recording; only the complete recording was analyzed.

Validation of automated counts. Twenty-four recordings were selected at random across all strains and recording days, coded, and scored manually by an observer blind to strain. Videos were played at one-quarter speed and every left and right midbody maximum over the whole recording was counted. Automated and manual counts agreed closely (Pearson r = 0.97; concordance correlation coefficient 0.95). The automated method counted a mean of 2.5 more bends per 10 s than the observer (95% limits of agreement −3.3 to +8.2; Supplementary Figure S2). This excess was concentrated in recordings the observer scored as coiling (mean +4.4 bends per 10 s, n = 9), compared with +0.75 in normally swimming worms (n = 8) and +1.9 in slow or stuck worms (n = 7). Strain-level conclusions were unchanged when the 73 of 200 recordings flagged by the software for coiling or irregular movement were excluded.

### Statistical analysis

Brood size was compared against wild type by two-sided Mann-Whitney U tests, with each P0 animal as one observation, preceded by a Kruskal-Wallis test across the panel. Embryonic and larval lethality were compared as plate-level fractions, each plate contributing one observation, by Mann-Whitney U against wild type. These tests were one-sided: wild type lies at the floor of the measurement, with no embryo failing to hatch on any plate, and the directional hypothesis is that loss of SWI/SNF function raises lethality. Brood size, which can move in either direction, was tested two-sided. Because ties were present (notably wild-type N2 had 0.000 embryonic lethality on every plate and *swsn-3* Δ/Δ had 0 brood on every animal), Mann-Whitney U p-values were computed using the asymptotic normal approximation with tie and continuity correction (SciPy default when ties occur). In both assays p-values were Holm-adjusted across all tested comparisons (eight comparisons for brood size; seven comparisons for embryonic lethality) and adjusted values are reported throughout.

For the larval feeding assay, in which genotypes were distributed unevenly across imaging days, genotype effects were estimated on raw corrected integrated density with a REML linear mixed model (CorrIntDen ∼ genotype + (1 | day), genotype fixed, day random; lme4/lmerTest with Satterthwaite degrees of freedom), with Holm correction across the four genotype comparisons against wild type (Figure 4C, Table S7). A two-sided one-sample Wilcoxon signed-rank test of same-day-normalized values against unity, with Bonferroni correction across four comparisons, was computed in parallel; where the two approaches differ we report the mixed model, which propagates uncertainty in the same-day wild-type mean. For the chemotaxis assay, genotype effects were estimated with a REML linear mixed model (chemotaxis_index ∼ genotype + (1 | day)) followed by Dunnett-style contrasts against wild type using emmeans (Figure 4D, Table S8). Analyses were performed in R using lme4 (Bates et al., 2015), lmerTest (Kuznetsova et al., 2017), and emmeans (Lenth and Piaskowski, 2017), and in Python using SciPy (Virtanen et al., 2020) and statsmodels (Seabold and Perktold, 2010).

Statistics (thrashing). The worm was the unit of analysis. Each mutant strain was compared with N2 worms recorded on the same days by two-sided Mann–Whitney U test on BBPS normalized to the same-day N2 mean, with Holm correction across the six strains (primary analysis). As a secondary analysis accounting for day-to-day variation, BBPS was fitted with a linear mixed model with strain as a fixed effect (N2 reference) and recording day as a random intercept (REML), with Holm correction across the six strain coefficients. Both analyses were repeated after excluding recordings flagged for coiling or irregular movement. Analyses used Python 3.13 with pandas 3.0, SciPy 1.18 and statsmodels 0.15 (script: thrashing_stats.py). Adjusted p < 0.05 was considered significant.

### Computational variant analysis

Variant annotations, including ClinVar classification (Landrum et al., 2020), gnomAD v2.1.1/v3 allele counts (Karczewski et al., 2020), REVEL (Ioannidis et al., 2016), CADD (Rentzsch et al., 2019), AlphaMissense (Cheng et al., 2023), EVE (Frazer et al., 2021), and ESM1b (Brandes et al., 2023), were collected via MyVariant.info (Xin et al., 2016) on 22 November 2026 for each site together with every other possible substitution at that position. Human ARID1B variants are reported in the clinical frame (UniProt isoform 3, Q8NFD5-3, 2,372 aa); structural calculations were performed on canonical Q8NFD5 (2,319 aa, the sole AlphaFold DB reference isoform) and converted by the verified +53 offset after position 1116. The 53-residue insertion lies within a completely disordered linker (pLDDT 21.9– 30.2; 40.8 Å from S2019 and 52.8 Å from M2035; PAE 30.0 Å), leaving the C-terminal BAF core (1678–2318 canonical = 1731–2371 isoform 3) 100% sequence-identical. Worm *let-526* calculations were performed on UniProt J7SA49 (isoform c, C01G8.9c, 1,768 aa; the exact isoform used to construct PSV073 M1289T and the sole AlphaFold DB model for *let-526*) at c1273 (corresponding to isoform-d S1246, UniProt X5M5M2, 1,741 aa) and c1289 (corresponding to isoform-d M1262). Explicitly tracking this 27-residue offset is essential because PSV073 was previously named M1262T in isoform-d coordinates, and isoform c independently encodes a different, non-orthologous methionine at position 1262 (c1262 = d1235); applying the retired isoform-d coordinate directly to the AlphaFold DB isoform-c model would target the wrong methionine 27 residues upstream of the true orthologous site (c1289). Isoforms c and d differ solely in a disordered N-terminal tail (47 vs. 20 aa; mean pLDDT 32.7; 55.2 Å from S1273 and 59.0 Å from M1289; PAE 30.0 Å) and are 100% identical across all remaining 1,721 consecutive residues (encompassing the ARID and C-terminal BAF core domains), so local structural and stability metrics at c1273/d1246 are unaffected. For BAF complex context (PDB 6LTH chain L), ARID1B clinical S2072 and M2088 map onto homologous human paralogue ARID1A (UniProt O14497) at S1985 and M2001 (a uniform −87 offset from clinical ARID1B, or −34 from canonical ARID1B). Human SMARCE1 (canonical isoform 1, Q969G3, 411 aa) and *C. elegans* SWSN-3 (single isoform Y71H2AM.17 / Q9BL39, 338 aa) are exact 1:1 matches between the clinical/allele-construction isoforms and AlphaFold DB models, aligning with a uniform −40 offset across the HMG box (Y73/Y33, Y126/Y86).

Full-length AlphaFold DB v6 models (AF-Q8NFD5, AF-J7SA49, AF-Q969G3, AF-Q9BL39; Jumper et al., 2021; Varadi et al., 2024) and their Predicted Aligned Error (PAE) matrices were analyzed for per-residue pLDDT confidence and rigid domain boundaries. Because ARID1B (73.9% <50 pLDDT), LET-526 (61.7% <50 pLDDT), and SMARCE1 (30.7% <50 pLDDT) contain extensive disordered regions outside their globular domains, all 3D superpositions, ClinVar feature stratifications, and cross-species ThermoMPNN background calibrations were restricted to ordered residues (pLDDT ≥ 70) and PAE-defined rigid domains. Restricting 3D superpositions to individual rigid domains avoids artefactual global offsets caused by variable inter-domain linker orientations in full-length models (e.g., whole-protein alignment of SMARCE1 onto SWSN-3 yields 10–21 Å apparent offsets across the HMG box despite 0.38 Å domain-level Cα RMSD).

Folding free-energy changes were computed with FoldX 5.1 (Delgado et al., 2019; RepairPDB followed by BuildModel, five runs per batch) on matched full-length AlphaFold models for both human and *C. elegans* orthologues, including 19-substitution saturation scans at all four sites. To ensure symmetric batch pooling across species in Tables S2 and S3, clinical estimates run in two independent 5-run batches (clinical and saturation-scan batches on identical repaired AlphaFold structures) were pooled across all 10 runs for human SMARCE1 (Y73C, Y73S, Y126D), worm SWSN-3 (Y33C, Y33S, Y86D), and worm LET-526 (M1289T, S1273F), while human ARID1B derives from a single 5-run batch and Figure 3A–D plots the 5-run saturation-scan batch throughout for internal all-19 consistency. Per-run FoldX output logs are archived for SMARCE1 and SWSN-3, whereas ARID1B and LET-526 values are archived as n = 5 batch summaries (with 10-run LET-526 means and SDs pooled analytically). FoldX estimates are interpreted alongside FoldX’s typical method error (∼0.5–1.0 kcal/mol SD) and published individual-mutation 95% folding uncertainty upper bound (±2.9 kcal/mol; Sapozhnikov et al., 2023); zero-variance deterministic runs (Y73S on human rep_A_af_full.pdb) are reported as <0.01 (deterministic runs). Because PDB 7CYU (crystallized construct GS + SMARCE1 66–134; 2.55 Å; Heo et al., 2020) lacks electron density for flanking residues 66–67 and 130–134 (modeled span 68–129), we ran a three-way missing-coordinates control on the identical sequence: full-length AF-Q969G3 (1–411), AF-Q969G3 restricted to 68–129, and PDB 7CYU chain A (68–129), with non-flanking sites Y73C/Y73S as controls. Flank removal on AlphaFold shifted these controls by only +0.10 kcal/mol while accounting for the large Y126D drop (+4.46 to +1.63 kcal/mol), whereas the smaller residual shift from AlphaFold restricted to residues 68–129 to crystal PDB 7CYU (+0.15 for Y73C, +0.88 for Y73S to +1.28, and +0.47 for Y126D to +2.10 kcal/mol) reflects generic AlphaFold-versus-crystal coordinate differences. Independent 3D structure-based stability predictions were obtained with ThermoMPNN (Dieckhaus et al., 2024; default Megascale-trained checkpoint) operating on the same full-length AlphaFold models (AF-Q8NFD5, AF-J7SA49, AF-Q969G3, AF-Q9BL39). Rigid-backbone rotamer scans were performed on a chi-angle grid (10° for χ1/χ2, 30° for χ3/χ4) flagging heavy-atom approaches <3.2 Å (<2.6 Å for N/O) as clashes.

Relative solvent accessibility (Shrake and Rupley, 1973; normalized to Tien et al., 2013), 4.5 Å wild-type side-chain heavy-atom contact shells (excluding i±1 sequence neighbors uniformly across all four sites; BLOSUM62 > 0 for conservative similarity; Henikoff and Henikoff, 1992), and polar hydrogen-bond geometry (≤3.2 Å for tight buried H-bonds, distinguishing non-local contacts from local i+1 backbone-amide contacts, and noting a fourth weak contact to clinical C2068 O [canonical C2015 O] at 3.48 Å at ARID1B S2072 [canonical S2019]) were computed from full-length AlphaFold models and mapped via domain-level Kabsch Cα superpositions (Kabsch, 1976; HMG box: SMARCE1 66–134 vs. SWSN-3 26–94, n = 69, Cα RMSD 0.378 Å; EHD2 core: ordered pLDDT ≥ 70 pairs in ARID1B 1678–2318 vs. LET-526 989–1593, 2.91 Å unpruned [n = 370] to 1.26 Å after one 3.5 Å outlier-pruning pass [n = 329]). Because no experimental SMARCE1 structure includes bound DNA (PDB 7CYU is DNA-free, and in PDB 6LTH/6LTJ chain Q only coiled-coil residues 172–276 of SMARCE1 are resolved; single-chain AF-Q969G3 inter-domain PAE between HMG 66–134 and 172–276 = 27.3 Å vs. 3.8 Å intra-HMG), DNA-facing orientation was evaluated by superposing the full-length AlphaFold SMARCE1 and SWSN-3 HMG boxes (validated against PDB 7CYU, 0.72 Å Cα RMSD across residues 68–129) onto DNA-bound mouse SOX4 (PDB 3U2B chain C construct residues 6–67 [UniProt Q06831 62–123] to SMARCE1 69–130; 1.98 Å full / 1.54 Å pruned 3-helix core [n = 51] Cα RMSD; Jauch et al., 2012) strictly as an unminimized rigid face-orientation template (Y73 OH and worm Y33 OH lie 2.19 Å and 1.92 Å from template DNA DT 8 O2, with 6 heavy atoms per chain within 2.5 Å of template DNA, confirming that the overlay is orientation-only rather than a docked complex; SMARCE1 preferentially binds distorted/four-way junction DNA, Heo et al., 2020). Complex context for ARID1B EHD2 was evaluated in the homologous human paralogue ARID1A (UniProt O14497, PDB 6LTH chain L, 3.0 Å cryo-EM; five modeled segments across residues 1639–2285; 82.6% sequence identity across 466 modeled EHD2 residues and 83.3% across segment 1954–2025; He et al., 2020), where ARID1A S1985 and M2001 (offset −87 from the ARID1B clinical frame and −34 from canonical ARID1B, corresponding to ARID1B S2072/S2019 and M2088/M2035, respectively) both lie within modeled segment 1954–2025. Operational computational transferability verdicts in Table S3 were assigned uniformly across all four modeled sites using four conjunctive criteria: (i) local superposed site Cα distance < 1.0 Å, (ii) cross-species all-19 FoldX saturation Pearson r ≥ 0.70, (iii) 4.5 Å wild-type contact-shell conservative similarity ≥ 80% with raw identity ≥ 40% (noting transparently that M2088 sits at the 40% raw-identity boundary [4/10] while achieving 80% conservative similarity [8/10] across a buried hydrophobic core where the remaining two substitutions, L2078 L to F and T2150 T to M, preserve or increase hydrophobicity), and (iv) no severe rigid-rotamer clash in either species (rotamer-scan verdict "fits" or "tight", not "clashes"). Sites meeting all four criteria were classified as Supported; ARID1B S2072 / LET-526 S1246 failed three of the four criteria simultaneously (FoldX r = 0.541 [0.375 excl. W/Y/P], shell conservation 20% identical / 60% similar [1/5 / 3/5], and severe rigid-rotamer clashes in both species, accompanied by collapse of the non-local buried H-bond network from two bonds to one) and was classified as Uncertain. Interactive 3D exploration was performed in Mol* (Sehnal et al., 2021), and 3D structural figure panels were rendered in UCSF ChimeraX v1.12 (Meng et al., 2023).

Regional missense constraint (observed/expected ratios and descriptive regional test-statistic p-values, noting that segment breakpoints are inferred under the same mutational expectation model rather than representing an independent hypothesis-free test of the HMG box) was taken from gnomAD v2 (Samocha et al., 2017; Karczewski et al., 2020), re-ordering inverted genomic-to-amino-acid bounds for reverse-strand SMARCE1 (chr17 minus strand) and mapping ARID1B regions consistently to clinical isoform-3 coordinates in Figure 1C (while retaining the two N-terminal gnomAD v2 transcript intervals). Local carrier counts across the ±10-residue window flanking SMARCE1 Y73 were additionally queried in gnomAD v4 (∼1.46 million alleles), where Y73 remains absent (AC = 0) and three ultra-rare singletons appear (P65Q, P65A, and HMG-box P69L; each AC = 1). Local 12 Å enrichment of ClinVar P/LP variants around each modeled site was assessed by permutation (5,000 permutations) using a leave-one-site-out background that excludes only the queried site itself (yielding n = 12 background variants at ARID1B M2088 [in ClinVar] vs. n = 13 at S2072 [absent from ClinVar, retaining M2088], and n = 8 at both SMARCE1 sites). Within-gene ordered-domain (pLDDT ≥ 70; excluding disordered regions from both P/LP and B/LB sets) ClinVar P/LP vs. B/LB separation was tested by two-sided Mann–Whitney U tests after excluding the index study variants (ARID1B M2035T; SMARCE1 Y73C, Y73S, Y126D) to prevent circularity, with Bonferroni adjustment across the two features tested per gene (RSA and ThermoMPNN): ARID1B n = 13 P/LP across 12 unique positions vs. 32 B/LB across 30 unique positions (raw p = 1.1 × 10⁻³ and 7.9 × 10⁻⁴; 2-feature adjusted p = 2.3 × 10⁻³ and 1.6 × 10⁻³), and SMARCE1 n = 9 P/LP across 7 unique positions (two variants each at residues 92 and 104) vs. 22 B/LB across 19 unique positions (raw p = 0.40 and 0.35; 2-feature adjusted p = 0.79 and 0.70; underpowered to detect separation). Human ARID1B EHD2 cellular abundance DMS scores were taken from Mermet-Meillon et al (2024).

## Acknowledgements

We thank the CHOP OMICs initiative and the Penn Worm Group. Some strains were provided by the CGC, which is funded by NIH Office of Research Infrastructure Programs (P40 OD010440).

## Competing interests

The authors declare no competing interests.

## Notes

### Competing Interest Statement

The authors have declared no competing interest.

