## Supplementary Tables and Figures for "Patient-identified variant models of Coffin-Siris syndrome in *Caenorhabditis elegans* reveal reproductive and developmental phenotypes"

### Supplementary Results & Figures

#### Table S1. Variant annotation.

| Variant | ClinVar (VCV ID) | gnomAD v2.1.1/v3 AC | REVEL | CADD | AlphaMissense | EVE | ESM1b |
|---|---|---|---|---|---|---|---|
| ARID1B S2072F | — | 0 | 0.701 | 30.0 | 0.990 | 0.867 | −14.85 |
| ARID1B M2088T | Likely pathogenic (VCV000689678) | 0 | 0.440 | 25.3 | 0.983 | 0.835 | −14.90 |
| SMARCE1 Y73C | Pathogenic / LP (VCV000030316) | 0 | 0.988 | 27.3 | 1.000* | 0.979 | −15.48 |
| SMARCE1 Y73S | Pathogenic (VCV000225845) | 0 | 0.995 | 29.4 | 0.999* | 0.973 | −16.82 |
| SMARCE1 Y126D | Pathogenic (VCV002855068) | 0 | 0.980 | 28.6 | 1.000* | 0.986 | −23.09 |

**Table S1. Variant annotation.** Annotations retrieved via MyVariant.info (Xin et al., 2016) on 22 November 2026 from ClinVar (Landrum et al., 2020), gnomAD v2.1.1/v3 (Karczewski et al., 2020), REVEL (Ioannidis et al., 2016), CADD (Rentzsch et al., 2019), AlphaMissense (Cheng et al., 2023), EVE (Frazer et al., 2021), and ESM1b (Brandes et al., 2023; negative log-likelihood ratio scores indicate predicted deleteriousness). *For SMARCE1, AlphaMissense values represent the maximum across 19 mapped isoforms (0.983–1.000) because canonical accession Q969G3 did not map directly in the bulk lookup.

#### Table S2. Structure-based predictions on matched full-length human AlphaFold models.

| Variant | FoldX ΔΔG (AF full) | Saturation floor | ThermoMPNN (AF full) | RSA (%) | 4.5 Å shell conservation (ident / sim) | ClinVar P/LP within 12 Å |
|---|---|---|---|---|---|---|
| ARID1B S2072F | +9.13 ± 4.97† | +0.70 | −0.09 | 2.9 | 1/5 ident (3/5 sim)‡ | 2 ($p = 0.27$) |
| ARID1B M2088T | +2.91 ± 0.07 | +0.47 | +3.43 | 0.0 | 4/10 ident (8/10 sim) | 4 ($p = 0.011$) |
| SMARCE1 Y73C | +0.81 ± 0.20§ | −1.33 | +0.67 | 32.8 | 5/5 ident (5/5 sim) | 4 ($p = 0.0094$) |
| SMARCE1 Y73S | +0.29 (<0.01; det.)§ | −1.33 | +1.52 | 32.8 | 5/5 ident (5/5 sim) | 4 ($p = 0.0094$) |
| SMARCE1 Y126D | +4.76 ± 0.35§ | +0.15 | +3.11 | 19.8 | 5/7 ident (7/7 sim) | 0 (ns) |

**Table S2. Structure-based predictions on matched full-length human AlphaFold models.** All values in Table S2 are computed on full-length human AlphaFold v6 models (AF-Q8NFD5 for

ARID1B; AF-Q969G3 for SMARCE1) so every site sits on a single matched convention. §For human SMARCE1, FoldX ΔΔG values pool all 10 independent runs on rep_A_af_full.pdb across the clinical 5-run batch (Y73C +0.65 ± 0.02, Y73S +0.29 [<0.01; deterministic runs], Y126D +4.46 ± 0.10) and saturation 5-run batch (Y73C +0.96 ± 0.18, Y73S +0.29 [<0.01; deterministic runs], Y126D +5.06 ± 0.19) to capture inter-batch spread alongside FoldX's method error (~0.5–1.0 kcal/mol typical SD; ±2.9 kcal/mol 95% upper bound, Sapozhnikov et al., 2023). †ARID1B S2072F FoldX ΔΔG (+9.13 ± 4.97 kcal/mol) is a rigid-backbone van der Waals clash artifact (+13.36 kcal/mol VdW clash) rather than an equilibrium stability estimate. ‡Contact shells use one uniform rule across all four sites: 4.5 Å wild-type side-chain heavy-atom contacts on full-length AlphaFold models excluding i±1 sequence neighbors (BLOSUM62 > 0 for similarity); at S2072, two additional residues contacted only by modeled mutant Phe (clinical L2101 to L1302 identical, T2147 to A1367 different; canonical L2048, T2094) are reported separately. ClinVar 12 Å permutation tests exclude only the queried site itself from the ordered P/LP set (yielding n = 12 background positions at M2088 [in ClinVar] vs. n = 13 at S2072 [absent from ClinVar], and n = 8 at each SMARCE1 site).

**Table S3. Cross-species structural equivalence across all four modelled sites.**

| Metric | ARID1B M2088 (can. M2035) / LET-526 M1289 | ARID1B S2072 (can. S2019) / LET-526 S1246 (c:S1273) | SMARCE1 Y73 / SWSN-3 Y33 | SMARCE1 Y126 / SWSN-3 Y86 |
| --- | --- | --- | --- | --- |
| Domain Cα RMSD / site Cα dist | 1.26 Å pruned (2.91 Å raw) / 0.87 Å | 1.26 Å pruned (2.91 Å raw) / 0.74 Å | 0.38 Å / 0.12 Å | 0.38 Å / 0.26 Å |
| FoldX ΔΔG, human / worm (kcal/mol) | +2.91 ± 0.07 / +3.45 ± 0.09§ | +9.13 ± 4.97* (clash) / −0.84 ± 1.45§ | C: +0.81 ± 0.20§ / +0.64 ± 0.02§; S: +0.29 (<0.01; det.)§ / +0.54 ± 0.08§ | +4.76 ± 0.35§ / +5.24 ± 0.04§ |
| All-19 FoldX saturation (r / ρ) | +0.775 / +0.647 | +0.541 / +0.574 (excl. W/Y/P: +0.375 / +0.438) | +0.980 / +0.963 | +0.953 / +0.933 |
| FoldX floor, human / worm | +0.47 / +0.24 (0 / 0 ≤ 0) | +0.70 / −2.85 (0 / 5 ≤ 0) | −1.33 / −1.24 | +0.15 / +0.19 (0 / 0 ≤ 0) |
| ThermoMPNN ΔΔG, human / worm | +3.43 / +2.18 | −0.09 / −0.60 | C: +0.67 / +0.86; S: +1.52 / +1.93 | +3.11 / +3.10 |
| ThermoMPNN r (saturated diagnostic; ordered pct) | +0.980 (84.5th of 129) | +0.963 (62.0th of 129) | +0.982 (68.6th of 86) | +0.982 (67.4th of 86) |
| Human DMS score; ThermoMPNN vs. | −1.65 (5.4th pct; 15/19 ≤ −1.2; Y −0.99 interm.; L/I/F tol.); r = | −1.56 (5.9th pct; 17/19 ≤ −1.2; M −1.05; Ala −0.40); r | — (no DMS) | — (no DMS) |

| | | | | |
| --- | --- | --- | --- | --- |
| DMS r (human / worm)‡ | −0.927 / −0.898 (excl. L/I/F: −0.58 / −0.49; excl. L/I/F/Y: −0.58 / −0.50) | = −0.246 / −0.191 (missed by both) | | |
| Rigid rotamer scan, human / worm | tight (0.18 Å) / tight (0.01 Å) | clashes (0.75 Å) / clashes (0.70 Å) | fits / fits | fits / fits |
| 4.5 Å shell conservation (ident / sim) | 4/10 (8/10 sim) | 1/5 WT (3/5 sim; +2 Phe) | 5/5 (5/5 sim) | 5/7 (7/7 sim) |
| Complex / DNA context | EHD2 buried core (~11.5 Å to SMARCA4, 3.0 Å 6LTH; 82.6% ARID1A id.) | EHD2 core (~8.3 Å to SMARCA4, 3.0 Å 6LTH; 82.6% ARID1A id.) | Concave DNA-proximal face (3U2B orientation-only; 2.19 Å overlap) | Buried, non-DNA-contacting core anchor (RSA 19.8% AF / 38.0% 7CYU) |
| Computational transferability | Supported (human DMS-confirmed) | Uncertain (flagged) | Supported (exposed DNA-proximal face) | Supported (core stability) |

**Table S3. Cross-species structural equivalence across all four modelled sites.** All values are computed on matched full-length AlphaFold v6 models (human AF-Q8NFD5 vs. worm AF-J7SA49 for ARID1B/LET-526; human AF-Q969G3 vs. worm AF-Q9BL39 for SMARCE1/SWSN-3). Operational computational transferability verdicts were assigned uniformly across all four sites using four conjunctive criteria: (i) local superposed site Cα distance < 1.0 Å, (ii) cross-species all-19 FoldX saturation Pearson $r \geq 0.70$, (iii) 4.5 Å wild-type contact-shell conservative similarity ≥ 80% (with raw identity ≥ 40%; M2088 sits at the 40% raw-identity boundary [4/10] but achieves 80% conservative similarity [8/10] across a buried nonpolar hydrophobic core where the remaining two substitutions, L2078 L to F and T2150 T to M, preserve or increase hydrophobicity), and (iv) no severe rigid-rotamer clash in either species (verdict "fits" or "tight", not "clashes"). ARID1B S2072 / LET-526 S1246 failed three of four criteria simultaneously (FoldX $r = 0.541$ [0.375 excl. W/Y/P], shell conservation 20% identical / 60% similar, and severe rigid-rotamer clashes in both species, with collapse of two non-local buried H-bonds to one) and was classified as Uncertain. *Rigid-backbone van der Waals clash artifact (+13.36 kcal/mol VdW clash; not an equilibrium ΔΔG). Pooled 10-run FoldX mean ± SD combining the 5-run clinical/variant and 5-run saturation-scan batches on identical repaired AlphaFold structures (human ARID1B values derive from a single 5-run batch; raw per-run .fxout logs are archived for SMARCE1 and SWSN-3, whereas ARID1B and LET-526 derive from archived batch summary CSVs, with pooled 10-run LET-526 means/SDs computed analytically from the two $n = 5$ batch summaries). Figure 3A–D plots the 5-run saturation-scan batch throughout for internal all-19 consistency (worm satscan clinical values: SWSN-3 Y33C +0.65, Y33S +0.57, Y86D +5.23; LET-526 M1289T +3.45, S1273F −0.83). ‡Human ARID1B EHD2 cellular abundance DMS from Mermet-Meillon et al. (2024); no analogous experimental DMS dataset is available for SMARCE1.

#### Table S4. Brood size.

| Strain | Allele | n (P0) | Brood size (mean ± SD) | Raw p | Holm-adjusted p |
| --- | --- | --- | --- | --- | --- |
| N2 | wild type | 10 | 245.7 ± 32.2 | — | — |
| PSV080 | *swsn-3*(Y33C) | 9 | 164.9 ± 85.4 | 0.030 | 0.091 |
| PSV082 | *swsn-3*(Y33S) | 8 | 181.1 ± 43.1 | 0.0021 | 0.012 |
| PSV052 | *swsn-3*(Y86D) | 5 | 264.2 ± 57.5 | 0.44 | 0.59 |
| PSV053 | *swsn-3*(Y86D) | 5 | 194.6 ± 71.3 | 0.30 | 0.59 |
| PSV073 | *let-526*(M1289T) | 8 | 142.4 ± 103.4 | 0.0099 | 0.040 |
| PSV040 | *swsn-3* Δ/*sC1* | 6 | 126.3 ± 86.8 | 0.0017 | 0.012 |
| — | *swsn-3* Δ/Δ | 5 | 0 ± 0 | 0.0022 | 0.012 |
| PSV059 | SMARCE1 humanization | 8 | 38.5 ± 40.1 | $4.6 \times 10^{-5}$ | $3.7 \times 10^{-4}$ |

**Table S4. Brood size.** Total progeny (unhatched embryos plus hatched larvae) produced per individual P0 animal over three daily transfers (n = individual P0 animals). Brood size differed significantly across all nine genotypes (Kruskal–Wallis $H = 37.49$, $df = 8$, $p = 9.4 \times 10^{-6}$; $n = 64$). Each genotype was compared against wild-type N2 by two-sided Mann–Whitney U test with Holm correction across all eight comparisons. *swsn-3* Δ/Δ values represent picked GFP− homozygous deletion adults segregating from balanced PSV040 (*swsn-3* Δ/*sC1*).

#### Table S5. Embryonic and larval lethality.

| Strain | Allele | Plates | Embryos | Embryonic lethality (mean ± SD) | Larval lethality | Surviving adults | Raw p | Holm-adjusted p |
| --- | --- | --- | --- | --- | --- | --- | --- | --- |
| N2 | wild type | 5 | 199 | 0.000 ± 0.000 | 0.007 | 0.993 | — | — |
| PSV080 | *swsn-3*(Y33C) | 7 | 242 | 0.133 ± 0.080 | 0.160 | 0.707 | 0.0021 | 0.015 |
| PSV082 | *swsn-3*(Y33S) | 7 | 271 | 0.043 ± 0.038 | 0.081 | 0.876 | 0.015 | 0.042 |
| PSV052 | *swsn-3*(Y86D) | 5 | 128 | 0.139 ± 0.168 | 0.074 | 0.788 | 0.036 | 0.042 |
| PSV053 | *swsn-3*(Y86D) | 5 | 159 | 0.062 ± 0.042 | 0.095 | 0.844 | 0.012 | 0.042 |
| PSV073 | *let-526*(M1289T) | 8 | 318 | 0.042 ± 0.042 | 0.066 | 0.892 | 0.010 | 0.042 |
| PSV040 | *swsn-3* Δ/*sC1* | 5 | 162 | 0.178 ± 0.092 | 0.107 | 0.715 | 0.0037 | 0.019 |
| PSV059 | SMARCE1 humanization | 6 | 168 | 0.413 ± 0.069 | 0.496 | 0.091 | 0.0027 | 0.016 |

**Table S5. Embryonic and larval lethality.** Fractions are means across plates. Embryo totals are given to indicate assay scale; statistical tests use plate fractions rather than pooled counts (one-sided Mann–Whitney U test vs. N2 using the asymptotic normal approximation with tie and continuity correction due to all-zero N2 ties, Holm-adjusted across all seven comparisons). Because *sC1*/*sC1* balancer homozygotes are viable Dpy (dpy-1), the 28.5% total pre-adult lethality in PSV040 reflects homozygous *swsn-3* deletion progeny rather than balancer lethality.

#### Table S6. Automated midbody thrashing.

| Strain | Allele | n (same-day N2) | Normalized BBPS | Mann–Whitney p, Holm (primary) | Mixed-model diff. (BBPS) | Mixed-model p, Holm | Conclusion |
| --- | --- | --- | --- | --- | --- | --- | --- |
| PSV059 | SMARCE1 humanization | 21 (26) | 0.58 | < 0.0001 | −1.08 | < 0.0001 | Reduced in both analyses |
| PSV040 | *swsn-3* Δ/*sC1* | 25 (26) | 0.74 | 0.0009 | −0.59 | 0.049 | Reduced (primary); borderline in day-adjusted model |
| PSV080 | *swsn-3*(Y33C) | 20 (18) | 0.80 | 0.66 | −0.53 | 0.14 | Not significantly different |
| PSV073 | *let-526*(M1289T) | 20 (18) | 0.86 | 1.0 | −0.40 | 0.28 | Not significantly different |
| PSV052 | *swsn-3*(Y86D) | 27 (21) | 0.87 | 1.0 | −0.35 | 0.30 | Not significantly different |
| PSV082 | *swsn-3*(Y33S) | 17 (18) | 0.92 | 1.0 | −0.24 | 0.36 | Not significantly different |

**Table S6. Automated midbody thrashing.** Body bends per second (BBPS) normalized to same-day N2 mean across 200 included worms over 10 recording days (N2, $n = 70$ across all 10 days; each mutant strain recorded on 3 days alongside N2). Primary analysis: two-sided Mann–Whitney U test on normalized BBPS vs. same-day N2 with Holm correction across six strains. Secondary analysis: linear mixed model (BBPS difference relative to N2) with recording day as a random intercept, Holm-adjusted across six strains. Sensitivity analysis excluding 73 recordings flagged for coiling or irregular movement (127 remaining): PSV059 (0.72 of N2, Mann–Whitney Holm $p = 0.003$) and PSV040 (0.76, $p = 0.016$) remain reduced in the primary analysis; no other strain differs from N2 (in the day-adjusted mixed model on this reduced set, no strain reaches significance after correction).

#### Table S7. Larval bead feeding.

| Strain | Allele | Worms (days) | Normalized median (IQR) | Normalized mean ± SD | LMM p (raw) | LMM p (Holm) | Wilcoxon p (Bonferroni) |
| --- | --- | --- | --- | --- | --- | --- | --- |
| N2 | wild type | 91 (7) | 0.847 (0.490–1.354) | 1.000 ± 0.723 | — | — | — |
| PSV080 | swsn-3(Y33C) | 47 (3) | 0.619 (0.335–1.204) | 0.995 ± 1.039 | 0.392 | 0.78 | 0.40 |
| PSV082 | swsn-3(Y33S) | 46 (3) | 0.540 (0.317–1.072) | 0.722 ± 0.563 | 0.073 | 0.22 | 0.0064 |
| PSV052 | swsn-3(Y86D) | 62 (3) | 0.355 (0.151–0.865) | 0.571 ± 0.594 | 0.00081 | 0.0032 | $1.5 \times 10^{-5}$ |
| PSV073 | let-526(M1289T) | 50 (3) | 1.093 (0.688–1.452) | 1.231 ± 0.767 | 0.408 | 0.78 | 0.49 |

**Table S7. Larval bead feeding.** Synchronized L1 gut fluorescence (corrected integrated density, CorrIntDen) after a 2-h fluorescent microsphere feed across 296 animals and 7 imaging days (N2, n = 91 across all 7 days; each variant tested across 3 days alongside same-day N2 controls). Values are normalized to the same-day N2 mean for display. Primary analysis: linear mixed model on raw CorrIntDen (CorrIntDen ~ genotype + (1 | day), genotype fixed, day random; lme4/lmerTest, Satterthwaite degrees of freedom) with Holm correction across the four genotype comparisons against N2. Parallel analysis: two-sided one-sample Wilcoxon signed-rank test of same-day-normalized values against 1.0 with Bonferroni correction across four comparisons.

#### Table S8. Adult chemotaxis toward 1% isoamyl alcohol.

| Strain | Allele | Plates (days) | Chemotaxis index (mean ± SD) | Median (IQR) | LMM contrast vs. N2 (SE) | Dunnett-adjusted p |
|---|---|---|---|---|---|---|
| N2 | wild type | 14 (7) | 0.824 ± 0.158 | 0.875 (0.772–0.940) | — | — |
| PSV080 | swsn-3(Y33C) | 6 (3) | 0.723 ± 0.365 | 0.920 (0.540–0.955) | −0.065 (0.102) | 0.94 |
| PSV082 | swsn-3(Y33S) | 6 (3) | 0.712 ± 0.148 | 0.695 (0.653–0.805) | −0.076 (0.102) | 0.90 |
| PSV052 | swsn-3(Y86D) | 6 (3) | 0.732 ± 0.355 | 0.910 (0.593–0.958) | −0.075 (0.100) | 0.90 |
| PSV073 | let-526(M1289T) | 6 (3) | 0.630 ± 0.345 | 0.750 (0.400–0.905) | −0.179 (0.100) | 0.27 |

**Table S8. Adult chemotaxis toward 1% isoamyl alcohol.** Plate-level chemotaxis index across 38 plates and 7 assay days (N2, n = 14 plates across all 7 days; each variant, n = 6 plates across 3 days alongside same-day N2 controls). Genotype effects were estimated with a REML linear mixed model (chemotaxis_index ~ genotype + (1 | day), genotype fixed, day random; lme4/lmerTest), followed by Dunnett-style contrasts against N2 (emmeans; unadjusted two-sided t-test p-values: PSV080, 0.53; PSV082, 0.46; PSV052, 0.46; PSV073, 0.084).

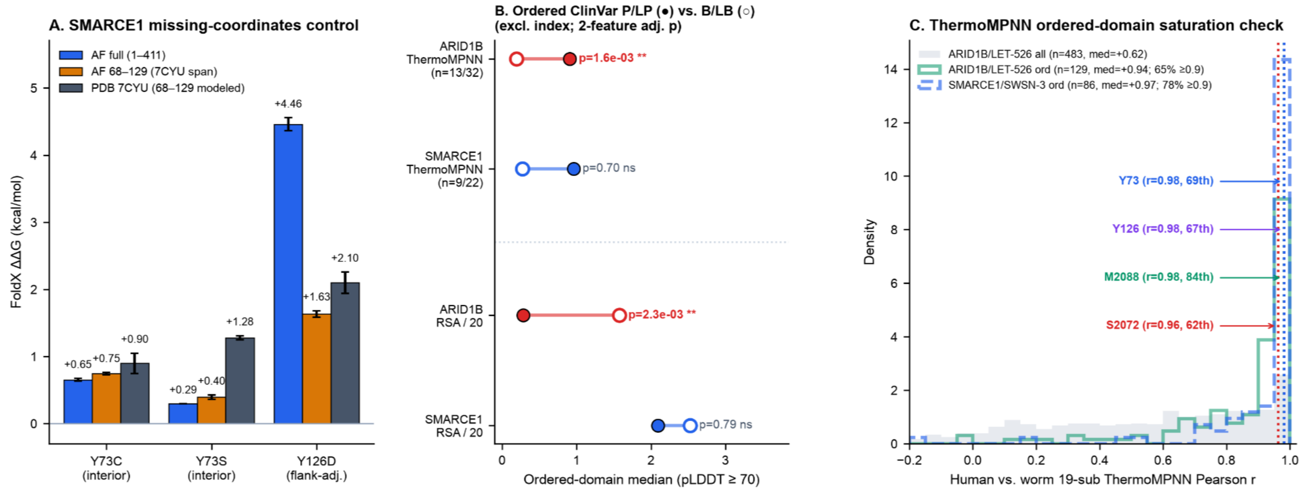


**Supplementary Figure S1. Computational controls and ordered-domain diagnostics.** (A) Three-way SMARCE1 missing-coordinates control comparing full-length AlphaFold (1–411), AlphaFold restricted to the modeled 7CYU span (68–129), and PDB 7CYU chain A (68–129 modeled from the 66–134 crystallized construct; 2.55 Å) for non-flanking controls Y73C/Y73S and flank-adjacent Y126D. Removing unmodeled flanking residues 66–67 and 130–134 on AlphaFold shifts these controls by only +0.10 kcal/mol (Y73C +0.65 to +0.75; Y73S +0.29 to +0.40) while reproducing the large Y126D drop ($+4.46 \pm 0.10$ to $+1.63 \pm 0.05$ kcal/mol; Y126 RSA 19.8% in full-length AF vs. 38.0% in 7CYU, whereas Y73 RSA is virtually unchanged at 32.8% vs. 30.4%). The residual shift from truncated AlphaFold to crystal PDB 7CYU (+0.15 for Y73C to +0.90; +0.88 for Y73S to +1.28; +0.47 for Y126D to $+2.10 \pm 0.16$ kcal/mol) reflects generic AlphaFold-versus-crystal coordinate differences, while noting that crystal density does not distinguish terminal construct fraying from native disorder. (B) Ordered-domain (pLDDT $\geq 70$) ClinVar P/LP (filled) vs. B/LB (open) medians excluding index study variants, showing 2-feature Bonferroni/Holm-adjusted Mann–Whitney p-values: ARID1B ($n = 13$ P/LP across 12 unique positions vs. 32 B/LB across 30 positions): ThermoMPNN +0.91 vs. +0.20 kcal/mol (raw $p = 7.9 \times 10^{-4}$, adjusted $p = 1.6 \times 10^{-3}$), RSA 5.7% vs. 31.5% (raw $p = 1.1 \times 10^{-3}$, adjusted $p = 2.3 \times 10^{-3}$); SMARCE1 (underpowered: $n = 9$ P/LP across 7 unique positions vs. 22 B/LB across 19 positions): ThermoMPNN +0.96 vs. +0.28 kcal/mol (raw $p = 0.35$, adjusted $p = 0.70$), RSA 41.9% vs. 50.5% (raw $p = 0.40$, adjusted $p = 0.79$). (C) Cross-species 19-substitution ThermoMPNN correlation distributions for unstratified ARID1B/LET-526 ($n = 483$, median +0.62) vs. ordered-domain conserved sites (ARID1B/LET-526 $n = 129$, median +0.94, 65% $\geq 0.9$; SMARCE1/SWSN-3 $n = 86$, median +0.97, 78% $\geq 0.9$), empirically demonstrating that ThermoMPNN correlation saturates near unity at conserved ordered sites (even flagged divergent site S2072 scores $r = +0.963$, 62nd percentile; M2088 84th, Y126 67th, Y73 69th) and cannot by itself discriminate local pocket divergence.

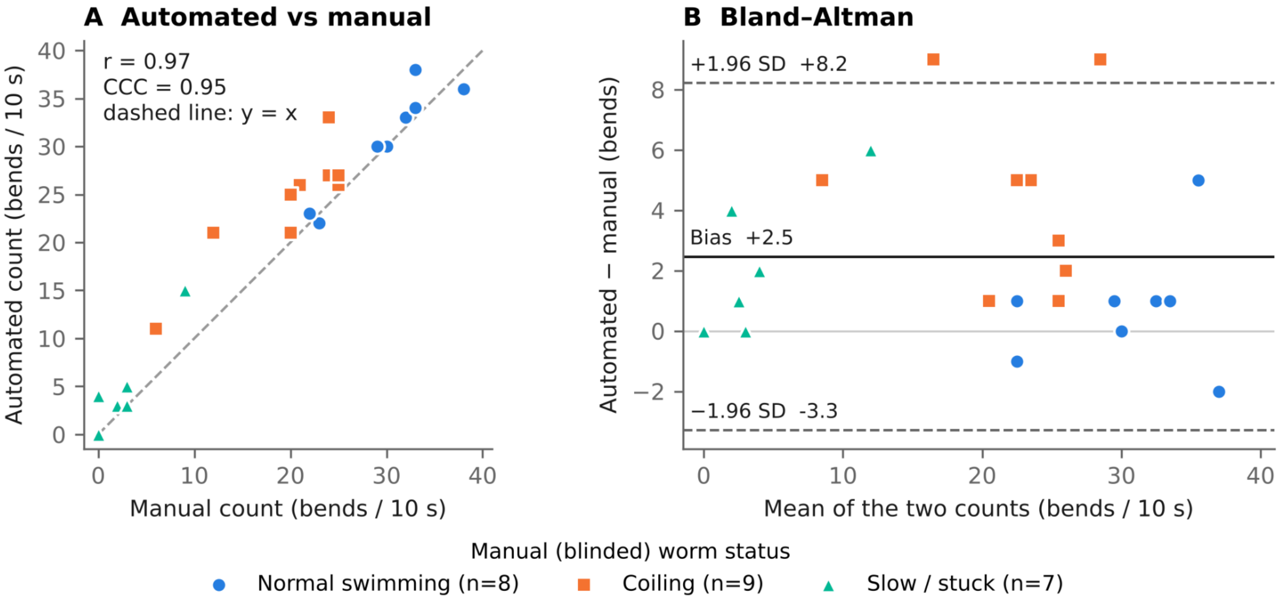


**Supplementary Figure S2.** Validation of automated thrashing counts against blinded manual scoring. Twenty-four recordings (10 s each) were selected at random across all strains and recording days and scored manually, blind to strain, at one-quarter speed. (A) Automated versus manual body-bend counts; dashed line, $y = x$. Pearson $r = 0.97$; concordance correlation coefficient (CCC) = 0.95. (B) Bland–Altman plot of the difference (automated − manual) against the mean of the two counts. Solid line, mean bias (+2.5 bends); dashed lines, 95% limits of agreement (−3.3 and +8.2). Symbols show the worm's status as scored by the blinded observer: normal swimming ($n = 8$, including 3 scored "unclear"), coiling ($n = 9$), slow or stuck ($n = 7$). Some points overlap exactly.
